# Population-Scale Single-Cell-Guided Reconstruction Reveals Cell-Specific Gene Expression Signatures of Cigarette Smoking

**DOI:** 10.64898/2026.12.02.770931

**Authors:** Xiao Zhang, Tianxiao Huan, Jiantao Ma, Chunyu Liu, Ming-Huei Chen, Florian Thibord, Mei Li, Jeffrey Haessler, Bharat Thyagarajan, Dongquan Chen, Jing Li, Alexander P. Reiner, Lifang Hou, Charles Kooperberg, Joanne M. Murabito, George O’Connor, Donald Lloyd-Jones, Andrew D. Johnson, Peter Munson, Roby Joehanes, Daniel Levy

**Affiliations:** Population Sciences Branch, Division of Intramural Research, National Heart, Lung, and Blood Institute, National Institutes of Health, Bethesda, MD, USA; Framingham Heart Study, Framingham, MA, USA; Nutrition Epidemiology and Data Science, Friedman School of Nutrition Science and Policy Tufts University, Boston, MA, USA; Department of Biostatistics, Boston University School of Public Health, Boston, MA, USA; Bordeaux Population Health Research Center, University of Bordeaux, Talence, Nouvelle-Aquitaine, France; Heersink School of Medicine, University of Alabama at Birmingham, Birmingham, AL, USA; Division of Public Health Sciences, Fred Hutchinson Cancer Center, Seattle, WA, USA; Department of Laboratory Medicine and Pathology, University of Minnesota, Minneapolis, MN, USA; Department of Epidemiology, School of Public Health, University of Washington, Seattle, WA, USA; Department of Preventive Medicine, Northwestern University Feinberg School of Medicine, Chicago, IL, USA; Department of Medicine, Section of General Internal Medicine, Boston University Chobanian and Avedisian School of Medicine and Boston Medical Center, Boston, MA, USA; Pulmonary Center, Boston University Chobanian and Avedisian School of Medicine, Boston, MA, USA; Center for Information Technology, National Institutes of Health, Bethesda, MD, USA

**Author notes:** **Corresponding author**: Daniel Levy. **First author and lead contact**: Xiao Zhang. **Contacts:** Tianxiao Huan, Jiantao Ma, Chunyu Liu, Ming-Huei Chen, Florian Thibord, Mei Li, Jeffrey Haessler, Bharat Thyagarajan, Dongquan Chen, Jing Li, Alexander P. Reiner, Lifang Hou, Charles Kooperberg, Joanne M. Murabito, George O’Connor, Donald Lloyd-Jones, Andrew D. Johnson, Peter Munson, Roby Joehanes.

## Abstract

**Background:** Cigarette smoking induces widespread molecular perturbations, yet its cell-specific effects remain poorly characterized in large population-based cohorts.

**Methods:** We leveraged single-cell-guided deconvolution of whole blood RNA sequencing to reconstruct expression profiles and identify cell-specific smoking-associated signatures in Framingham Heart Study participants (389 current, 1,784 former, and 2,553 never smokers), with independent replication. Cell-specific profiles (13,396 genes) were reconstructed in 20 cell types, including leukocytes, erythrocytes, and platelets. We compared blood cell composition by smoking status and performed differential expression analyses at both the whole blood (bulk) and cell-specific levels to identify smoking-associated molecular signatures. Disease enrichment and mediation analyses were conducted to investigate potential links between cell-specific expression signatures and disease-related traits.

**Results:** Smoking is associated with changes in blood cell composition and widespread cell-specific gene expression alterations. Some genes exhibited widespread smoking-associated expression changes across multiple cell populations, whereas others showed distinct cell-specific patterns that were not readily apparent in bulk analyses, such as *GPR15* in T cells, monocytes, and neutrophils, and *LRRN3* in B cells, T cells, and monocytes. Disease enrichment and mediation analyses highlighted potential links between smoking-related cell-specific expression patterns and smoking-related diseases. For example, *ALDH2* mediated smoking-associated blood pressure effects (proportion mediated [PMR] = 36%-59%), *IL1B* mediated reduced lung function measures (PMR = 7%-31%), and *CD28*, *ITGAM*, and *HP* mediated kidney function effects (PMR = 7%-16%).

**Conclusion:** Our findings demonstrate that single-cell-guided reconstruction of population-scale bulk transcriptomic data can reveal cell-specific smoking-associated expression signatures that are obscured in conventional bulk analyses. These findings provide insights into potential cell-specific molecular pathways linking cigarette smoking to disease risk and may inform future preventive strategies and therapeutic target discovery at the cellular level.

## Introduction

Cigarette smoking remains a leading preventable cause of disease worldwide and it contributes to more than 480,000 deaths annually in the US^1^. Smoking adversely affects multiple organ systems and is linked to a wide range of conditions, including cardiovascular diseases, kidney diseases, respiratory diseases, and various cancers^1–3^. Many of these conditions involve smoking-induced acute and chronic inflammation, which can impaired immune cell function, disrupting normal immune responses, and ultimately contribute to the onset and progression of smoking-related diseases^4, 5^.

Of note, smoking prevalence among US adults declined from 42% in 1965 to 12% in 2022, and former smokers (FS) now outnumber current smokers (CS), with more than half of all individuals who ever smoked having successfully quit^6^. While this progress is encouraging, the adverse effects of smoking can take decades to decline toward those of never smokers (NS)^7^. To better understand the consequences of smoking, population-scale studies have investigated the molecular changes associated with tobacco exposure and its impact on human health^8–13^. In the largest microarray-based meta-analysis to date, Huan et al^8^ evaluated the effects of smoking status on whole-blood gene expression. Nowak et al^10^ analyzed transcriptomic data derived from immunomagnetically sorted human immune cells and highlighted smoking-associated transcriptomic signatures in specific lymphocytes that may reflect immune dysregulation. Several other studies have investigated single-cell level expression changes associated with smoking in lung tissue and peripheral blood mononuclear cells (PBMCs)^4, 14^. For example, Martos et al^4^ applied single-cell RNA sequencing (scRNA-seq) to investigate cell-specific molecular alterations in PBMCs that are associated with serum cotinine level, a biomarker of recent tobacco exposure. These scRNA-seq studies, however, often involved small sample sizes that limited their statistical power to detect infrequently expressed genes and signals from low-abundance cell populations associated with smoking.

Despite the insights from existing population-based and single-cell studies, our understanding of the molecular consequences of smoking and the roles of specific cell types in smoking-induced diseases, remains incompletely understood, especially when examined at higher cellular resolution and across large cohorts. Here, we harness the strength of complementary study designs by leveraging publicly available scRNA-seq data for cell deconvolution and reconstruction of bulk transcriptomic data from participants in the Framingham Heart Study (FHS), which served as the discovery cohort, and conducted independent replication in the Women’s Health Initiative (WHI) and the Coronary Artery Risk Development in Young Adults (CARDIA) study, as well as in platelet-enriched RNA-seq data from the FHS. We report cell type- and subtype-level analyses that reveal smoking-associated molecular signatures, some of which are not readily apparent in bulk transcriptomic analyses, underscoring the value of cellular-resolution approaches.

## Results

### Study sample characteristics

Characteristics of the study participants are provided in **Supplementary Table S1**. The overall study design and workflow are summarized in **Figure 1**. A total of 4,726 FHS participants were included in discovery. Genetic relatedness was accounted for by including genetically defined relatedness groups as a random effect. No monozygotic twins were included. At baseline, the mean age of the discovery cohort was 56 years, 54% were women; 8% were CS, 38% were FS, and 54% were NS. On average, FS participants were older than those from CS and NS. In the FHS, FS also tended to have a higher body mass index than CS and NS, a commonly observed trend that has been linked to post-cessation weight gain^15^. Similar trends were observed in the replication cohorts.

**Figure 1.**
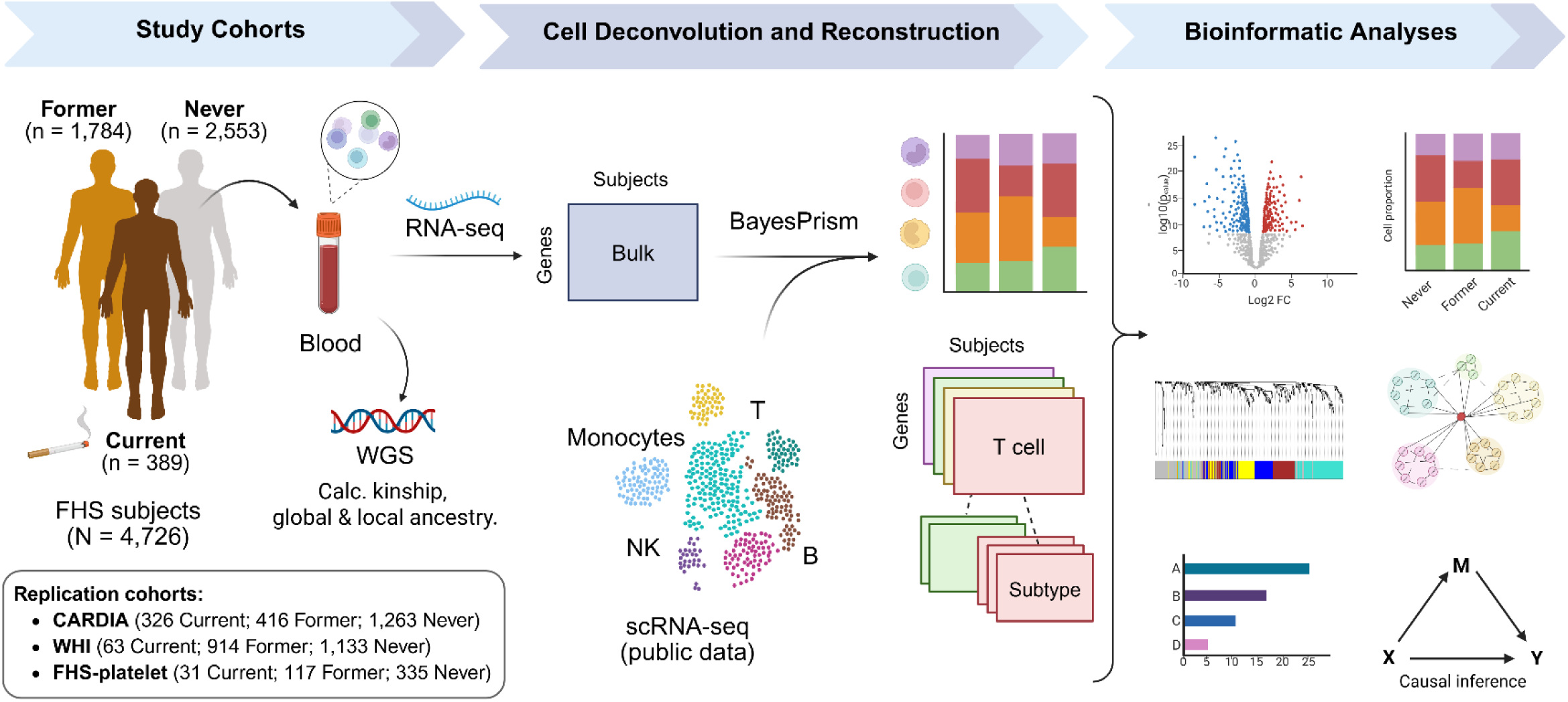
Study workflow. Overview of the discovery and replication cohorts, BayesPrism-based deconvolution and reconstruction of cell-specific gene expression using public scRNA-seq datasets, and downstream differential expression, cell-composition, network, pathway, and causal inference analyses.

### Blood cell transcriptomic compositions

Transcriptomic data were derived from whole blood, which comprises a mixture of blood cell populations. Characteristics of the scRNA-seq datasets are provided in **Table S2**. A total of 20 cell clusters were annotated from scRNA-seq datasets and used as reference in the cell deconvolution analysis (**Figure S1** and **Table S3**). These include two B-lymphocyte subtypes (B.1 and B.2, collectively denoted as B cells), four T-lymphocyte subtypes (T.1–T.4, collectively denoted as T cells), three monocyte subtypes (Mono.1–Mono.3), five neutrophil subtypes (Neut.1–Neut.5), two erythrocyte subtypes (red blood cells; RBC.1 and RBC.2, collectively denoted as RBCs), as well as natural killer cells (NKs), dendritic cells (DCs), platelets, and a mixed population of proliferating immune (Prolif) cells.

In FHS, transcriptome-derived cell fraction estimates indicated that neutrophils were the most abundant cell population, followed by NKs and monocytes, with substantial inter-individual variability observed across these major immune cell populations (**Figure S2** and **Table S4**). In contrast, B cells, RBCs, platelets, and Prolif cells showed lower estimated transcriptomic contributions with relatively limited variability. At the cell subtype levels, Neut.5, T.3, and Mono.1 were the predominant drivers of variation within their respective major cell types. Similar patterns were observed in the replication cohorts that used whole blood. The estimated cell compositions derived from FHS bulk RNA-seq showed significant positive correlations with automated cell-type analyzer measurements in the same individuals (Pearson’s r = 0.34 to 0.78, P < 2.2e-16), supporting the validity of the deconvolution estimates based on whole blood transcriptomic data (**Figure S3**).

To determine whether smoking alters circulating blood cell populations, transcriptome-derived cell compositions were compared across smoking groups. Compared with NS, CS exhibited lower estimated cell fractions of DCs, NKs, RBCs, and platelets, and a higher estimated cell fraction of neutrophils (**Figure 2** and **Table S5**). In contrast, no significant differences in transcriptome-derived major cell type transcriptomic compositions were observed between FS and NS, suggesting reversal of changes following smoking cessation. At the cell subtype level, however, we observed differences in Mono.3, Neut.5, and T.3 in FS compared with NS.

**Figure 2.**
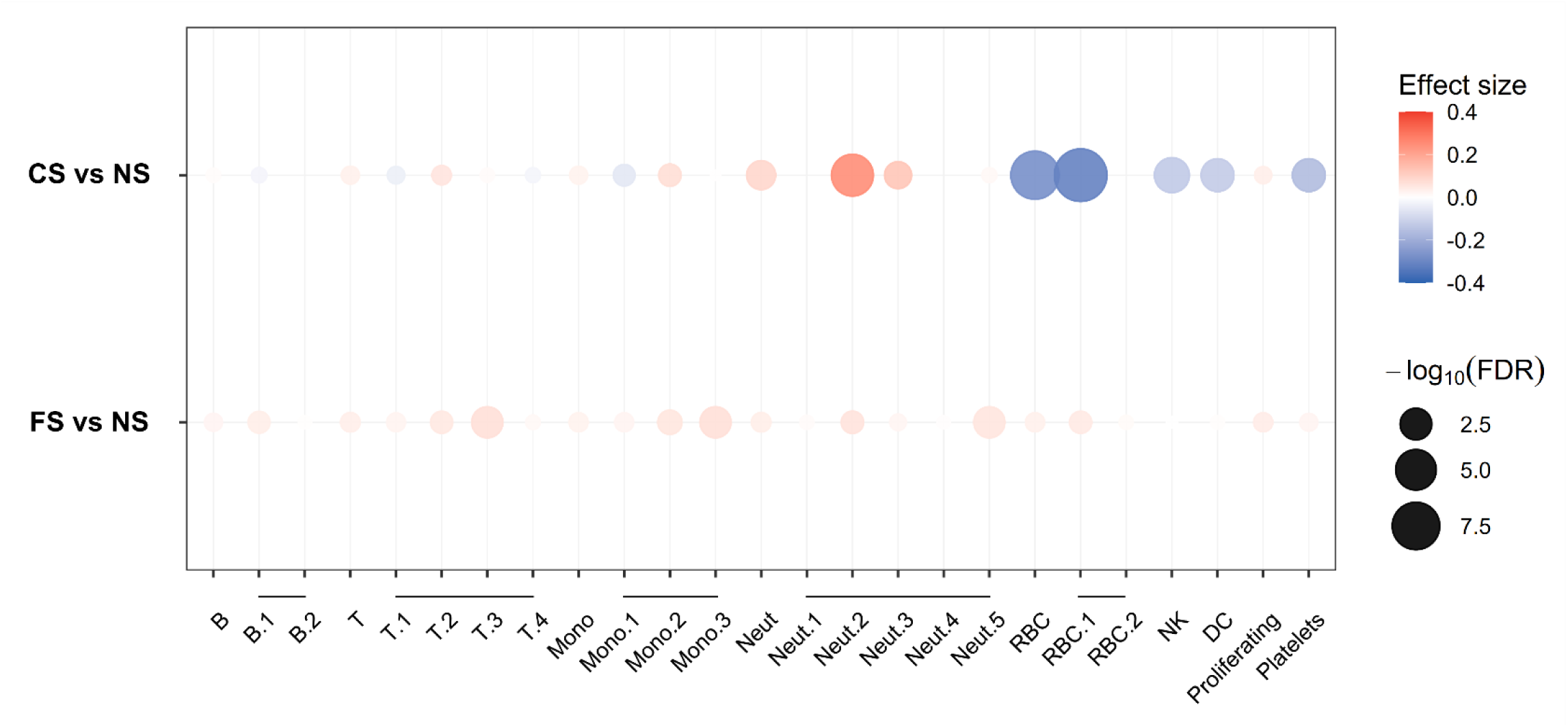
Comparison of estimated cell composition by smoking status. Associations of current smokers (CS) and former smokers (FS) with estimated blood cell proportions relative to never smokers (NS). Color indicates effect size, and bubble size represents −log_10_(FDR). Mono, monocytes; Neut, neutrophils; RBC, red blood cells; NK, natural killer cells; DC, dendritic cells.

### Smoking-associated gene expression signatures in whole blood

To systematically characterize smoking-associated transcriptional alternations, differential expression analyses were performed sequentially at the bulk, major cell type, and cell subtype levels. At the bulk level, a total of 22,982 differentially expressed genes (DEGs; 46% of protein-coding genes) were identified between CS and NS, at false discovery rate (FDR) < 0.05, including 16,631 upregulated and 6,351 downregulated genes (**Figure 3A** and **Table S6**). In comparison, a total of 23,901 DEGs were identified between FS and NS, including 18,204 upregulated and 5,697 downregulated genes. Notably, 73% (17,530) of FS-associated DEGs overlapped with significant CS-associated DEGs, indicating that most DEGs remain persistently altered even after one year or more of smoking cessation. Consistent with previous findings^8^, adjustment for alcohol consumption or physical activity had minimal effects on smoking-associated DEGs (**Figure S4**). Given the similarity of results and the potential for overadjustment of smoking-related effects, these variables were not included in the main analyses. Accordingly, bulk differential expression analyses were performed without adjustment for estimated cell composition to capture the overall transcriptomic effects of smoking, followed by cell type-specific analyses to resolve cell-specific changes.

**Figure 3.**
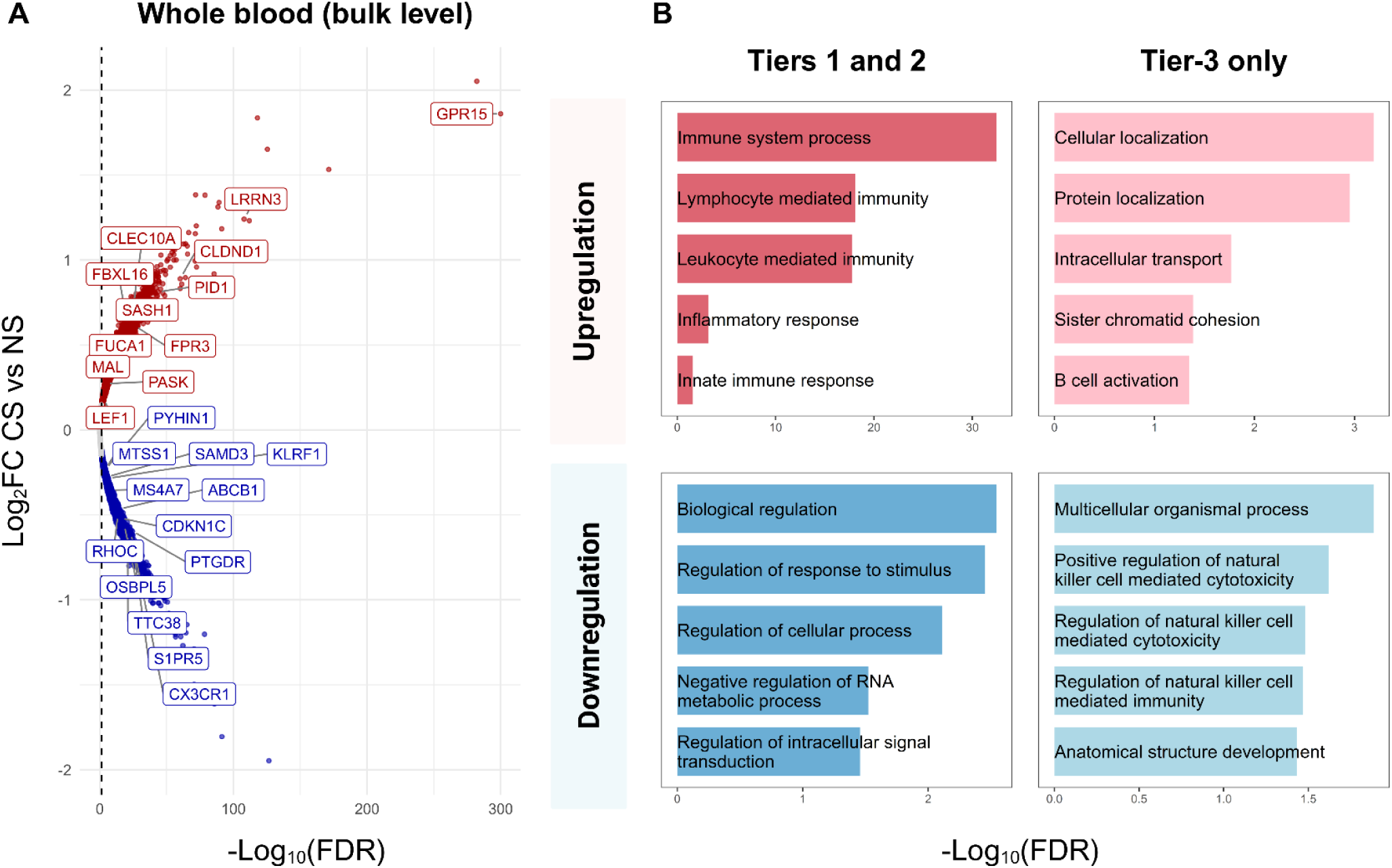
Differential gene expression and biological process enrichment analyses of smoking-associated whole-blood transcriptomes. (A) FHS bulk CS vs NS differentially expressed genes (DEGs), with top 25 CS-associated DEGs reported in Huan et al.^8^ labeled. Red and blue indicate upregulated and downregulated genes, respectively. (B) Gene ontology biological process enrichment analyses of upregulated and downregulated Tier-1 and Tier-2 DEGs and Tier-3 DEGs. Bar length represents -log_10_(FDR).

To evaluate the robustness and generalizability of the identified DEGs, cross-cohort DEG overlap and directional concordance were assessed in the replication cohorts. The DEG overlap proportion was defined as the proportion of DEGs identified in the replication cohorts that were also observed in FHS. For CS versus NS comparisons, at FDR <0.05, 72% and 74% of CS-associated genes identified in CARDIA and WHI, respectively, overlapped with those in FHS (**Table S7**). Among overlapping genes, effect sizes showed weak-to-moderate correlation between discovery and replication cohorts (**Figure S5**). Linear regression analyses indicated attenuation of effect sizes in the replication cohorts. Despite this attenuation, a large proportion of CS-associated effects retained directional consistency (83% in CARDIA and 81% in WHI). Similar patterns were observed for FS versus NS comparisons and were consistent with findings from the microarray-based meta-analysis^8^. Together, these results support the reproducibility of the FHS findings, demonstrating substantial cross-cohort consistency despite modest quantitative concordance of effect sizes.

The DEGs were classified into three confidence tiers based on cross-cohort DEG overlap and direction of effect concordance: Tier-1 (high confidence; 3,901 genes) included genes shared by FHS, CARDIA, and WHI (FDR < 0.05); Tier-2 (moderate confidence; 8,354 genes) included genes shared by FHS and one replication cohort; and Tier-3 (exploratory; 10,727 genes) included FHS-only DEGs (see details in **Materials and Methods**). The upregulated Tier-1 and Tier-2 genes in CS were significantly enriched for biological processes including immune system process (FDR = 4e-33), inflammatory response (FDR = 7e-04), and lymphocyte/leukocyte mediated immunity (FDRs = 8e-19 and 2e-18, respectively), supporting the notion that smoking shifts circulating immune cells toward an activated, proinflammatory, and metabolically active state, which is a hallmark of smoking-related systemic inflammation (**Figure 3B** and **Table S8**). Similar observations were found in FS-associated upregulated genes. Among the downregulated Tier-1 and Tier-2 genes in CS, significant enrichment was observed for biological processes related to response of stimulus (FDR = 4e-3), intracellular signaling (FDR = 0.04), and RNA metabolism (FDR = 0.03), indicating suppression of transcriptional regulation, signaling activity, and post-transcriptional activity in response to smoking. Upregulated Tier-3 genes in CS also showed enrichment for immune-associated process (B cell activation, FDR = 0.045), suggesting that these sets of DEGs may also capture plausible smoking-associated signals observed in CS that warrant further investigation despite being identified only in FHS.

### Smoking-associated gene expression signatures in major cell types

Bulk analyses provide an overall picture of genes associated with smoking but cannot resolve the specific cell populations driving the observed differences due to cellular heterogeneity. Following quality control of the single-cell reference and bulk RNA-seq datasets, 13,396 genes shared between the two datasets were retained for cell-specific differential expression analyses. This gene set is dominated by protein-coding genes (∼91%) and with smaller contributions from pseudogenes and other non-coding RNAs. The discovery and replication cohorts were subsequently reconstructed into cell type-specific expression profiles. The reconstructed estimates were assessed using confidence metrics and reference-derived pseudobulk expression to limit potential false positives (see **Materials and Methods**). Expression levels of canonical cell-type marker genes were compared between whole-blood bulk RNA-seq and reconstructed cell-specific expression profiles (**Figure S6**). The identified cell-specific DEGs provided the basis for subsequent network, disease enrichment, and mediation analyses.

Across the major cell populations, compared with NS, CS-associated DEGs from both the combined Tier-1 and Tier-2 groups as well as the Tier-3 group showed enrichment for cell-specific and immune-related biological processes, with 1,289 DEGs shared among the examined major cell types (**Figure 4** and **Tables S9-S26**). For example, in neutrophils, the upregulated Tier-1 and Tier-2 groups were enriched in B cell mediated immunity (FDR = 2e-3), mononuclear cell differentiation (FDR = 4e-3), and regulation in macrophage activation (FDR = 0.045), whereas downregulated Tier-3 genes were enriched in T cell receptor signaling and regulation of myeloid leukocyte cytokine production (FDRs = 0.02). These results suggest broad immune crosstalk and coordinated regulation across multiple immune cell lineages. Similar observations were seen among FS-associated DEGs. Among these, 75% to 82% of FS-associated DEGs overlapped with significant CS-associated DEGs.

**Figure 4.**
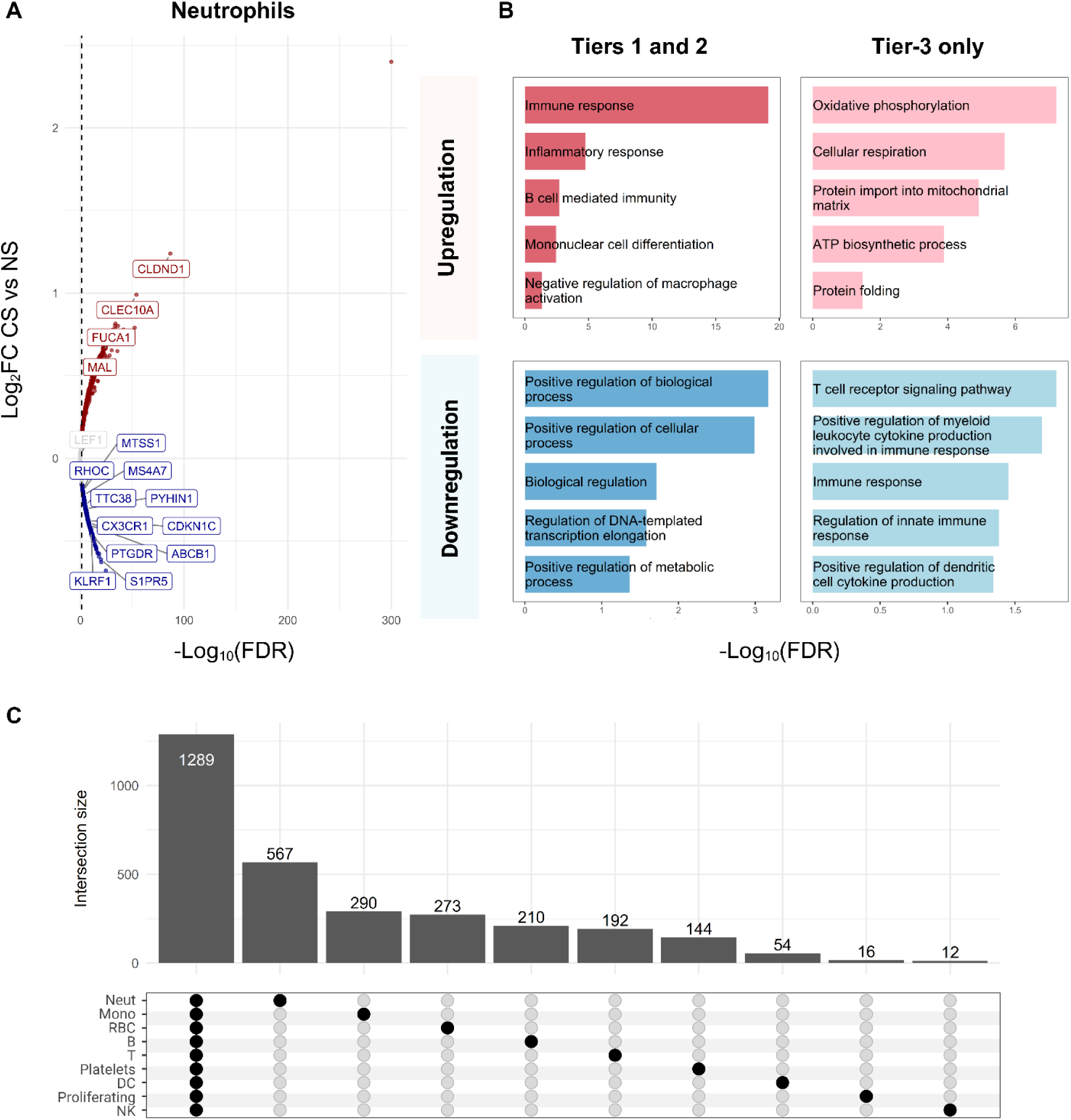
Differential gene expression and biological process enrichment analyses of reconstructed neutrophils associated with smoking. (A) Reconstructed neutrophil DEGs, with 16 out of top 25 CS-associated DEGs reported in Huan et al.^8^ labeled. (B) Gene ontology biological process enrichment analysis. (C) UpSet plot showing shared and unique DEGs across the nine examined major blood cell types.

Cross-cohort DEG overlap proportion were calculated as previously described (**Table S7** and **Figure S7**). Compared with bulk analysis, the reconstructed cell-specific expression analyses showed stronger effect size concordance and reduced attenuation across cohorts, suggesting that deconvolution may reduce signal attenuation caused by cellular heterogeneity in bulk data. Similar agreement was observed in the platelet-specific analysis. Furthermore, 53% to 75% of the PBMC cell-specific DEGs identified in FHS were overlapped in Martos et al.^4^, with moderate-to-high concordance. Similar findings were observed for FS versus NS.

To characterize the cell-specific contributions to previously reported bulk smoking-associated signatures, the top 25 CS-associated DEGs reported by Huan et al^8^ were evaluated across the reconstructed major cell types (**Figure 5**). Some DEGs including *GPR15*, *LRNN3*, *FPR3*, *SASH1*, and *PID1* exhibited cell-specific smoking-related expression patterns that were masked in bulk RNA-seq analysis. *GPR15* and *LRRN3* were among the most significant and consistently reported smoking-associated signatures. *GPR15* showed cell-specific expression and smoking effects in T cells, monocytes, RBCs, and platelets. Similarly, *LRRN3* also demonstrated strong cell-specific effects in B cells, DCs, and Prolif cells. *FPR3* exhibited DC-specific expression and smoking effects, whereas *SASH1* was enriched exclusively in RBCs. *PID1* showed monocytes and DC-specific expression and smoking effects and was additionally enriched in platelets and RBCs. In contrast, some bulk signatures, such as for *CLDND1* and *S1PR5,* displayed no cell-specific pattern across the examined major cell types. These findings demonstrate that conventional bulk-level analyses may obscure cell-specific signatures and support the reliability and importance of the reconstructed cell-specific profiles.

**Figure 5.**
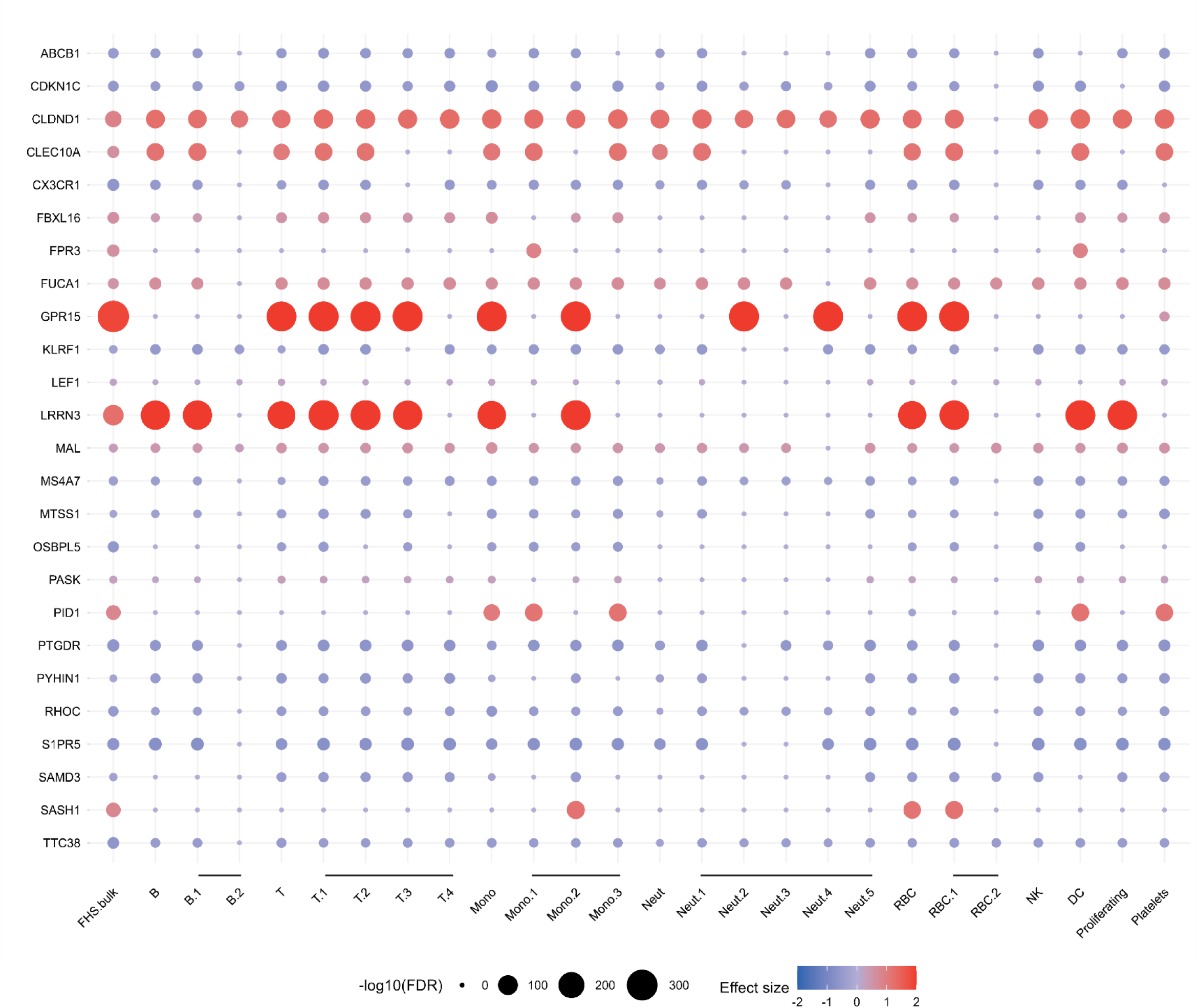
Effect sizes of the top 25 smoking-associated differentially expressed genes across reconstructed blood cell types and subtypes. Effect sizes are shown for CS vs NS. Color indicates effect size, with red and blue representing positive and negative effects, respectively, and bubble size represents -log_10_(FDR).

### Smoking-associated gene expression signatures in cell subtypes

Cell subtypes with distinct gene expression profiles were reconstructed for four major leukocyte populations (neutrophils, monocytes, T, and B cells), as well as RBCs. Within phenotypically similar cell subtypes, CS-associated DEGs were also enriched in cell-specific and immune-related biological processes (**Tables S27-S36**). Consistent patterns were also observed among FS-associated DEGs. Likewise, 73% to 82% of FS-associated DEGs overlapped with significant CS-associated DEGs across cell subtypes. Compared to bulk level results, cell subtype level analyses also showed stronger effect size agreement, reduced attenuation, and higher directional concordance in both CS versus NS and FS versus NS (**Table S7** and **Figure S7**).

The top 25 CS-associated DEGs identified in Huan et al ^8^ were also evaluated for cell-specific effects across available cell subtypes against their corresponding major cell types (**Figure 5**). Several genes lacking clear cell-specific expression or CS-associated effects at the major cell cluster level exhibited differential subtype-specific patterns, highlighting the value of cell subtype-level analyses. For example, *CLDND1* showed broadly distributed CS-associated effects across most examined major cell types and subtypes, except RBC.2. In contrast, *S1PR5* showed no clear cell-specific pattern across major cell clusters; however, it exhibited subtype-specific expression and CS-associated effects in B.1, Neut.1, 4, and 5, and RBC.1. In addition, genes that showed cell-specific expression and CS-associated effects at the major cell cluster level also exhibited distinct subtype specificity. For example, *GPR15* showed subtype-specific expression and CS-associated effects in Mono.2, most T-cell subtypes (except T.4), in RBC.1, as well as in Neut.2 and Neut.4, although the CS-associated effects appeared attenuated at the overall neutrophil cluster level (diluted signal). Similar scenarios were also seen for *SASH1* and *FPR3*, which both exhibited subtype-specific expression patterns and CS-associated effects within monocytes subtypes but not at the overall monocyte cluster level.

### Co-expression network analysis of smoking-associated genes

To better understand the molecular mechanisms underlying smoking-associated transcriptional alterations beyond individual DEGs, network-based co-expression analyses were performed on replicated DEGs from analyses of CS versus NS (Tiers 1 and 2). Genes co-expressed within CS-associated modules may reflect coordinated molecular and physiological processes that contribute to smoking-related transcriptional alterations. Within each module, a driver (hub) gene was defined as the gene with the highest degree of connectivity within a transcription factor regulatory network. Using this criterion, a unique set of 26 hub genes emerged across the examined cell types and subtypes, spanning 65 CS-associated modules (**Table S37**). These hub genes are involved in post-transcriptional and inflammatory regulation, cellular homeostasis, intracellular trafficking, structural remodeling, and cell survival, suggesting coordinated regulation of multiple biological processes in response to smoking. Among these, *PIP4K2A* emerged as the dominant hub gene, appearing in 18 CS-associated modules associated across B cells, monocytes, neutrophils, NKs, T and Prolif cells. *PIP4K2A* encodes a lipid kinase involved in phosphoinositide signaling and, although it is not widely recognized as a canonical smoking-associated gene, its recurrent appearance across multiple cell-specific modules suggests a central regulatory role in coordinating smoking-related molecular responses across diverse cell types. *CD44* was the second most frequently identified hub gene; it encodes a cell surface glycoprotein involved in cell adhesion, migration, and immune activation, further highlighting its potential role in coordinating cell-specific responses to smoking.

Consistent with the functional roles of the identified hub genes, the 65 CS-associated modules were enriched for pathways involved in RNA processing, immune and inflammatory responses, cellular clearance mechanisms, intracellular trafficking, cellular remodeling, and DNA repair (**Table S37**). In particular, pathways related to mRNA splicing and RNA metabolism were frequently enriched across multiple co-expression modules, particularly in neutrophils, highlighting coordinated changes in gene networks associated with smoking and suggesting that smoking may influence post-transcriptional regulation and transcript isoform usage in these cells. Together, these findings indicate that smoking-associated genes operate within coordinated co-expression networks that include shared cross-cell signaling pathways and cell subtype-specific regulatory hubs linked to smoking.

### Linking cell-specific smoking-associated genes to complex human diseases and traits

To characterize the disease relevance of cell-specific smoking-associated genes, gene-disease ontology enrichment analyses were conducted across cell clusters, and enrichment patterns were compared among cellular populations using an exploratory FDR threshold of 0.10. Across cell populations, CS-associated genes were predominantly enriched for immune and autoimmune disorders (**Table S38**), consistent with the widespread enrichment of immune and inflammatory-related biological processes among CS-associated DEGs (**Tables S18-26** and **S32-36**). Notably, several smoking-related health outcomes showed overlapping but distinct patterns of enrichment across cell populations. For example, cardiovascular disease terms were primarily enriched among monocytes, neutrophils, T cells, RBCs, and platelets. Disease terms related to kidney diseases were observed in monocytes, T cells, RBCs, and platelets. Disease terms related to respiratory function were enriched across DC, monocytes, and neutrophils, T cells, platelets. Together, these findings suggest that smoking-associated cell-specific transcriptional changes converge on immune and inflammatory pathways that may be relevant to downstream smoking-related diseases.

To investigate the role of cell-specific smoking-associated expression changes in relation to downstream disease risk, mediation analyses were performed for hypertension, nephritis, and respiratory diseases (selected because corresponding clinical phenotypes were available in both the discovery and replication cohorts). Genes associated with hypertension are enriched in Mono.3 (FDR = 0.09), T.4 (FDR = 0.01), and platelets (FDR = 0.05) (**Figure 6A** and **Table S38**). *ALDH2*, encoding mitochondrial aldehyde dehydrogenase 2, was found to be consistently associated with hypertension, systolic (SBP) and diastolic blood pressure (DBP) in Mono.3, T.4, and platelets and replicated in CARDIA (**Figure 6B** and **Table S39**). Smoking-associated upregulation of *ALDH2* mediated 36% to 59% of the effects of smoking on hypertension and SBP, with indirect and direct effects acting in the same direction.

**Figure 6.**
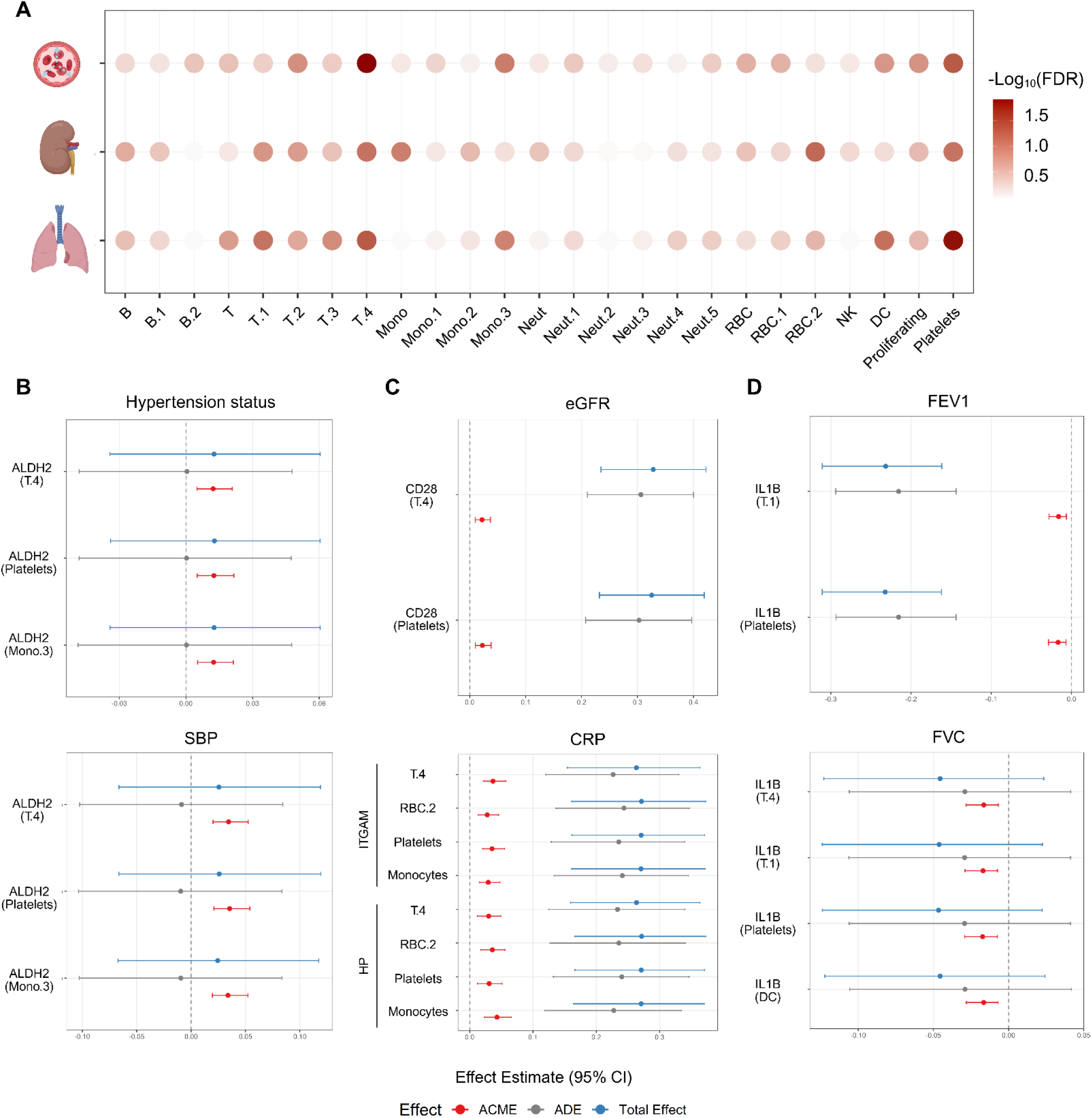
Disease enrichment and mediation analyses of smoking-associated cell-specific genes. (A) Disease enrichment of smoking-associated DEGs across reconstructed blood cell populations for hypertension, nephritis, and respiratory system disease. Color indicates enrichment significance. (B–D) Forest plots of mediation analyses showing mediator effect (ACME), direct effect (ADE), and total effects, with 95% confidence intervals (CIs), for cell-specific mediators associated with hypertension and blood pressure traits (B), kidney function and inflammation traits (C), and lung function traits (D). SBP, systolic blood pressure; eGFR, estimated glomerular filtration rate; CRP, C-reactive protein; FEV1, forced expiratory volume in 1 second; FVC, forced vital capacity.

Nephritis, a condition characterized by renal inflammation, is enriched among CS-associated DEGs in monocytes (FDR = 0.097), T.4 (FDR = 0.08), platelets (FDR = 0.08), and RBC.2 (FDR = 0.06) (**Figure 6C** and **Table S39**). Using estimated glomerular filtration rate (eGFR) as a marker of kidney function (poor kidney function is associated with lower eGFR), platelet enriched and T.4 expressed *CD28*, encodes T cell co-stimulatory receptor CD28, significantly mediated the association between smoking and eGFR and was replicated in CARDIA, accounting for approximately 7% of the total effect. This suggests that *CD28*-mediated pathways contribute to observed variation in eGFR. The positive mediated effect suggests that *CD28*-related pathways partially offset, but do not eliminate, the overall detrimental effect of smoking on kidney function. Using circulating C-reactive protein (CRP) as a marker of systemic inflammation, we identified several inflammation-linked transcriptomic mediators of the relation of smoking to nephritis. Notably, the cell-specific nephritis-linked genes *HP*, *LYN*, *NFKB1*, and *SLC39A8* were also represented in inflammation-related pathways. For example, *HP* (haptoglobin), crucial for kidney health, significantly mediated the association between smoking and CRP in T.4, platelets, RBC.2, and monocytes. In addition, *ITGAM*, a gene involved in leukocyte adhesion and immune activation, mediated the association in T.4, RBC.2, and monocytes. Together, these findings suggest that a subset of smoking-associated transcriptomic mediators linked to nephritis may contribute to kidney disease through immune and inflammatory pathways in specific cell populations.

Last, using forced expiratory volume in 1 second (FEV1) and forced vital capacity (FVC) as surrogate measures of impaired lung function, we found that respiratory system diseases were enriched in platelets (FDR = 0.01), T.1 and DC (FDRs = 0.07), and T.4 (FDR = 0.05) (**Figure 6D** and **Table S39**). Of these genes, *ADM* and *IL1B* were implicated in inflammatory-related pathways. Notably, *IL1B*, encodes a key regulator of inflammatory signaling, mediated 7% of the smoking-associated reduction in FEV1 that was specific to platelets and T.1, and with 29% to 31% of the reduction in FVC through platelets, T.1, T.4, and DC, suggesting that inflammation-linked transcriptomic mediators may contribute to smoking-associated impairment in lung function, particularly reduced lung volume.

## Discussion

Early population studies^8, 11–13^ using bulk whole-blood transcriptomics identified smoking-associated gene expression signatures, but could not discern the cellular origins of these signals. More recently, the advent of scRNA-seq has provided cell-specific resolution, but its use has been limited to relatively small cohorts^4, 14^. Transcriptome reconstruction methods bridge these complementary approaches by leveraging large-scale bulk RNA-seq data together with single-cell data (as reference) to infer cell-specific expression profiles. This framework enables population-level investigation of cell-specific molecular mechanisms while retaining the statistical power of large population-based studies. The present study extends this paradigm by integrating transcriptome reconstruction with network and mediation analyses to identify candidate cell-specific pathways linking smoking exposure to clinically relevant smoking-related phenotypes. Several key findings emerged. First, we found that smoking is associated with alterations in the composition of blood cell populations. Second, smoking is associated with widespread gene expression changes at the bulk, major cell type, and cell subtype levels, resulting from the substantially larger sample size and use of high-throughput sequencing compared with previous studies ^8, 10–13^. Third, cell-specific analyses revealed substantial heterogeneity in smoking-associated molecular responses that was not always apparent in bulk analyses, underscoring the importance of investigating smoking-related molecular changes at cellular resolution. Fourth, co-expression network analyses identified cell-specific regulatory modules and hub genes associated with smoking, providing additional insights into the molecular networks underlying smoking-associated transcriptional changes. Finally, disease enrichment and causal inference analyses highlighted inflammation as a potential link between cell-specific smoking-associated transcriptional changes and downstream diseases, with inflammation-linked genes implicated in kidney and respiratory diseases and mediating smoking-associated inflammatory and clinical phenotypes.

In contrast to the absolute cell counts measured by automated cell analyzer, as reported by Pedersen et al^16^, we observed that smoking is associated with decreased estimated transcriptomic contributions of NKs, DCs, RBCs, and platelets in FHS and these findings replicated in an independent cohort. Importantly, cell-type proportions estimated from transcriptomic data were positively and significantly correlated with automated cell analyzer proportions from the same individuals, supporting the validity of the estimated cell composition. Moreover, reduced platelet counts have been reported among smokers, consistent with the direction of the decreased estimated platelet proportion observed in this study^17, 18^. Nevertheless, these results reflect changes in relative transcriptomic contributions rather than absolute circulating blood cell counts. The observed differences between estimated transcriptomic cell compositions and absolute blood cell counts may additionally reflect differences in study populations and analytical approaches, warranting further investigation.

At the bulk level, a large proportion (∼54%) of smoking-associated and replicated DEGs were pseudogenes and non-coding RNAs. Although traditionally, pseudogenes were considered nonfunctional “junk” genes, growing evidence supports important regulatory roles for pseudogenes in human diseases^19^. Their widespread association with smoking suggests potential contributions to smoking-related disease risk and its progression and warrants further investigation. Furthermore, smoking-associated gene enrichment in RBCs and platelets likely originates from transcriptional programs established in their respective precursor cells prior to enucleation and maturation. These findings challenge the traditional view of anucleated cells as largely passive bystanders and suggest that they may have greater relevance as contributors to human disease than previously recognized, consistent with emerging evidence^20–23^. A direct effect of smoking on reticulocytes and megakaryocytes remains possible.

Our cell-specific analyses demonstrated that smoking-associated transcriptional responses are highly heterogeneous across circulating blood cell populations, highlighting the importance of investigating smoking-related molecular alterations at cellular resolution. Several well-established smoking-associated genes, such as *GPR15* and *LRRN3*, exhibited distinct cell-specific expression patterns that were not apparent at the bulk level, providing greater biological insight into the cellular origins of smoking-associated molecular changes.

Co-expression analyses identified *PIP4K2A* as one of the most frequently observed smoking-perturbed hub genes. Although *PIP4K2A* is not widely recognized as a canonical smoking-associated gene, Huang et al^24^ reported that elevated *PIP4K2A* expression in CD8+ T cells is associated with rapid lung function decline in patients with chronic obstructive pulmonary disease. This observation is consistent with the present findings, in which *PIP4K2A* was upregulated in smoking-associated T-cell signatures, supporting a potential role for its encoded protein in smoking-related impaired lung function. Moreover, *CD44*, the second most frequently identified hub gene, encodes a cell surface glycoprotein involved in cell-cell interactions, adhesion, migration, and immune activation (**Table S37**). Consistent with its identification as a hub gene in B cells and specific monocyte and neutrophil subtypes, mouse studies have linked *Cd44* (Mouse Genome Informatics [MGI]:88338) deficiency to abnormalities in leukocyte migration, macrophage function, neutrophil physiology, and inflammatory responses^25^. These findings suggest that CD44 protein may play a central role in coordinating smoking-associated immune and inflammatory processes across multiple blood cell types.

Mediation analyses identified several biologically plausible mediators among CS-associated genes, linking smoking-associated transcriptional alterations to downstream disease risk. We found evidence that *ALDH2* mediates smoking-associated blood pressure traits in Mono.3, T.4, and platelets; ALDH2 has established roles in endothelial regulation of blood pressure and platelet activation^26, 27^. Consistent with our findings, genetic studies have linked the *ALDH2* locus to monocyte and platelet traits^28^, while *Aldh2* (MGI:99600) mutant mice exhibit altered leukocyte populations^25^, suggesting that *ALDH2* may influence smoking-related cardiovascular risk through both vascular and immune mechanisms. Similarly, *CD28* mediated the smoking-eGFR association in platelets and has been linked to platelet and kidney-related traits^28^. Experimental studies further demonstrate that CD28 activation protects against renal injury through regulatory T-cell expansion and suppression of inflammation^29^, suggesting a previously underrecognized role for platelet-immune interactions in smoking-associated impaired kidney function. Moreover, the identification of *HP* in RBC.2 is consistent with its role in limiting hemoglobin-mediated oxidative damage and kidney injury, and is supported by multiple renal phenotypes observed in *Hp* mutant mice (MGI:96211)^25^. Furthermore, *ITGAM* has been associated with smoking behavior, autoimmune diseases, and kidney traits in GWAS^28^; while *Itgam* (MGI:96607) mutant mice exhibit abnormalities in leukocyte migration and inflammatory responses^25^. Genetic and experimental studies (MGI: 96543) have linked *IL1B* to respiratory diseases^25, 28^, and the similar mediation effects observed across multiple cell populations suggest that IL1B represents a shared inflammatory pathway contributing to smoking-associated pulmonary disease. Collectively, the enrichment of kidney- and respiratory disease-linked genes in inflammatory pathways, together with the mediation findings, supports inflammation as a potential mechanism connecting smoking-associated transcriptional alterations to downstream disease phenotypes. Given that gene expression and clinical phenotypes were measured concurrently, temporality could not be established in the present study. Nevertheless, the mediation analyses identified biologically plausible candidate mediators for future longitudinal and experimental studies to evaluate causal pathways linking smoking to disease risk.

Furthermore, the FHS reconstructed platelet profile showed only moderate agreement with the platelet-enriched RNA-seq dataset (**Table S7**). This level of concordance may have been attenuated by several factors. First, platelet-enriched RNA-seq may contain residual leukocyte or other non-platelet transcripts (**Figure S2**). Second, the reconstructed platelet transcriptomes were inferred from whole-blood RNA-seq, whereas the comparison dataset was generated from platelet-enriched RNA-seq, reflecting differences in biosample type and processing. Third, the two datasets were generated from different blood collections separated by several years, during which age, smoking exposure, and smoking status may have changed. Together, these factors likely contributed to the observed differences, while supporting the feasibility of reconstructing platelet transcriptomes from whole-blood RNA-seq.

The current study has several limitations that warrant consideration and should be addressed in future studies. First, the reconstructed cell-type expression profiles rely on reference-based deconvolution using a reference panel that combined whole blood and PBMC scRNA-seq data to maximize cell-type coverage. Although this approach may have introduced technical variation, future studies using larger whole-blood only single-cell reference datasets generated under standardized protocols may further improve deconvolution accuracy and the characterization of rare cell populations. Second, the number of reconstructed genes depends on the number of transcripts captured in the scRNA-seq library. As single-cell technologies continue to advance, this limitation is expected to diminish in importance. Third, the present study focused on smoking status. Future studies incorporating smoking cessation duration and cumulative smoking exposure may provide additional insights into the persistence and dose-dependent effects of smoking on gene expression. Fourth, disease-gene ontology enrichment analyses reflect statistical associations rather than causal relations. To address this limitation, we performed causal inference analyses linking smoking-associated genes with smoking-associated diseases or traits to provide additional support for our observed associations statistically and with relevant published human and animal validation supporting their roles. Finally, nicotine concentrations differ between conventional cigarettes and e-cigarettes. Emerging studies have explored the deleterious health impact of e-cigarettes30. Future studies should compare smoking-associated genes identified from cigarette exposure with those associated with e-cigarette use, as well as evaluate e-cigarette-related disease risks.

## Conclusions

In conclusion, this study demonstrates the value of cell-specific deconvolution and transcriptomic reconstruction for uncovering disease-associated signatures hidden within bulk RNA-seq data. Smoking-associated DEGs and disease-related signals exhibit marked cellular heterogeneity and are consistently replicated across independent cohorts, supporting the robustness and generalizability of the findings. This framework provides a scalable approach for investigating cell-specific disease mechanisms in large population-based transcriptomic studies.

## Materials and Methods

### Study participants

This study included a total of 9,044 participants from three independent cohorts, as part of the National Heart, Lung, and Blood Institute’s (NHLBI) Trans Omics for Precision Medicine (TOPMed) program^31^; source data are available upon request (https://topmed.nhlbi.nih.gov/). The FHS served as the discovery cohort, with study inclusion and exclusion criteria previously described^32, 33^. The WHI (https://www.whi.org/), CARDIA (https://sites.uab.edu/cardia/), and a platelet-enriched transcriptomics data^34^ from the FHS were used for replication. The characteristics of participants in each cohort are summarized in **Table S1**. All study participants provided written informed consent for examinations and collection of genetic materials, and approval of each cohort’s protocol was obtained from the corresponding Institutional Review Board.

Smoking status was determined through self-reported questionnaires. Participants were classified as CS if they averaged at least one cigarette per day during the past year. Those who had previously met that threshold but had abstained for more than one year were categorized as FS. NS were defined as individuals who reported having never smoked cigarettes.

### Whole-genome sequencing (WGS) and data processing

Sequencing took place at a designated NHLBI TOPMed sequencing center (Broad Institute of MIT and Harvard) on the HiSeq X platform. Both sequencing and data processing were conducted using standardized protocols across all centers, with reads aligned to the GRCh38/hg38 reference genome. BAM files were then submitted to the TOPMed Informatics Research Center for realignment and generation of harmonized BAM files. Sequencing for a sample was deemed complete when the average nuclear DNA coverage was at least 30X. The genetic information from TOPMed version Freeze 12c were used in this investigation.

WGS data were used to obtain kinship coefficient (KC), and global (GA) and local ancestry (LA). WGS data were processed with PLINK v2.0 (www.cog-genomics.org/plink/2.0/)^35^. Variants were first extracted using the --*snps-only* option, followed by filtering based on minor allele frequency (MAF > 0.05), a missing genotype rate < 5% (--*geno* 0.05), and Hardy-Weinberg equilibrium (P_HWE_ > 1e-6). Samples with more than 10% missing genotype data were excluded. Pairwise KC were estimated, with the --*make-king* function to assess genetic relatedness among participants in each cohort to ensuring robust and unbiased results. Individuals with KC ≥ 0.10 were annotated as one pedigree group. Both GA and LA were estimated using FLARE^36^, with the 1000 Genomes Project Phase 3 as the reference panel^37^. Only continental-level ancestry groups (i.e., European, African, East and South Asian) were considered in the GA analysis. At each biallelic SNP, the two haplotypes were coded as 0 (non-European ancestry) or 1 (European ancestry), corresponding to 0/0, 0/1, 1/0, or 1/1. The LA scores of the two haplotypes were summed to obtain an estimated diploid ancestry dosage ranging from 0 to 2, where 0 denotes fully non-European ancestry and 2 denotes fully European ancestry. For each gene, the estimated diploid ancestry dosages were averaged across SNPs within ±1 Mb of the gene boundaries, with the resulting average defined as the gene-specific LA. Because both the discovery and replication cohorts comprise admixed populations, and with the majority of FHS participants who self-identified as being of European descent, we adjusted for European-ancestry proportions at both the individual and gene levels by calculating GA and LA, thereby enabling meaningful comparisons between the discovery and replication cohorts.

### Transcriptomics and data processing

RNA-seq was conducted at designated NHLBI TOPmed contract laboratories, following a standard protocol for data processing, as previously described^38^. Peripheral whole-blood samples were collected from 4,726 FHS participants, including participants from the Offspring cohort (Exam 9), New Offspring Spouse and Third Generation cohorts (Exam 2), Omni1 (Exam 4), and Omni2 (Exam 2) using 2.5 mL PAXgene tubes (PreAnalytiX, Hombrechtikon, Switzerland). The University of Washington conducted centralized processing of the RNA-seq data. Raw sequence reads in FASTQ format were aligned to the GRCh38/hg38 human genome reference to produce BAM files. The aligned data were then processed using the TOPMed RNA-seq pipeline that incorporated RNA SeQC^39^ to generate standard QC metrics. FHS platelet-enriched RNA-seq data were generated from 578 participants in the Third Generation cohort who attended Exam 3, of whom 65% (n = 375) were included in the discovery cohort at Exam 2. Platelet collection, sequencing, and data processing procedures have been described previously^34^. Expression levels were quantified at the gene level and reported as read counts using annotations from GENCODE v48 for FHS, WHI, and CARDIA. Expected counts were used to detect outlier samples and as input in cell deconvolution analyses. Outlier samples were defined as those with library sizes > 3 standard deviations from the mean and were excluded.

### Cell reference data processing and annotations

To construct a well-representative reference, with adequate sample size at both the subject and cell levels, a total of 27 individuals reported as healthy controls, comprising 10,434,078 features (cells), were obtained from four independent sources^40–44^. The characteristics of healthy control participants in the scRNA-seq data sets are provided in **Table S2**. These datasets, derived from either whole blood (majority; 74%) or PBMCs, were used to construct the scRNA-seq reference to maximize coverage of major circulating blood cell populations. This reference was subsequently applied for cell deconvolution and reconstruction analyses in both the discovery and replication cohorts, including the whole blood-derived datasets in WHI and CARDIA, except in the analysis of platelet-enriched RNA-seq dataset from the FHS. The 27 controls are intended to capture baseline transcriptional variation without disease-related bias, providing a representative reference for deconvoluting gene expression in mixed or disease samples. We hypothesized that the variation observed across studied individuals reflects underlying phenotypic differences, even in the absence of overt disease.

The sparse matrix of 27 scRNA-seq datasets were processed via *Seurat* v5^45^ for quality controls by retaining cells with 200 < nFeature_RNA < 4,500, 200 < nCount_RNA < 30,000, and percent.mt < 5. Cells that did not meet these three metrices were considered low quality cells and eliminated from further analyses. We aim to only retain high quality blood cells. Data normalization and variance stabilization were performed using the Seurat embedded SCTransform function. Batch effects were corrected using the Harmony integration approach, followed by clustering analysis in Seurat v5. Dimensionality reduction techniques such as principal component analysis and uniform manifold approximation and projection were applied for visualization in Seurat. Differentially expressed features were identified using the FindAllMarkers function. This function compares each cluster to all other cells, identifying both positive and negative markers. Cluster annotations for major cell types and subtypes were hand-curated with canonical marker genes for blood cells (**Table S3**). A marker gene was required to be expressed in at least 30% more cells in the cluster of interest than in all other cells (pct.1 − pct.2 ≥ 0.30). Circulating blood cells, such as eosinophils, which typically constitute 0.5–1% of leukocytes in healthy individuals, and mast cells, which are exclusively tissue-resident and rarely found in circulating blood, were not identified in the reference datasets and were therefore not studied in subsequent analyses.

### Deconvolution and cell-specific gene expression reconstruction

Cell deconvolution was performed using InstaPrism^46^, a computationally efficient implementation of the BayesPrism framework^47^. The scRNA-seq reference expression profile generated above, together with the gene-by-sample bulk RNA-seq matrix, served as input to InstaPrism. InstaPrism implements the Bayesian generative framework of BayesPrism using a derandomized fixed-point algorithm that replaces Gibbs sampling and directly computes posterior mean estimates of cell-type fractions. Following deconvolution, cell-type-specific gene expression profiles were reconstructed from the posterior deconvolution estimates using the scRNA-seq-derived reference. The estimated cell type fractions represent the relative transcriptomic contribution of each cell type to the bulk RNA-seq sample rather than absolute hematologic cell proportions. To evaluate the accuracy of the deconvolution approach, InstaPrism was additionally validated using the 27 scRNA-seq datasets. The 27 subject-level pseudobulk RNA-seq profiles were generated by aggregating single-cell transcriptomes and analyzed using InstaPrism, and the estimated cell fractions were compared with the known cell fractions derived from the single-cell annotations using Spearman correlation. InstaPrism demonstrated strong agreement with the ground truth, with a median Spearman correlation of 0.72 across subjects (**Table S40**).

The reconstructed cell-specific counts were normalized using gene length–corrected trimmed mean of M-values^48^. The first five principal components (PCs), selected based on elbow plots, were extracted from each normalized cell-specific expression profile to capture major sources of variation and unmeasured biological factors. Cell composition analyses were performed across individuals using Dirichlet regression with the *DirichletReg* R package v0.7-1^49^, with NS as the reference group.

### Differentially expressed genes (DEG) associated with cigarette smoking

The DEG analyses were performed at three levels: bulk level and for annotated major cell types and subtypes. The normalized expression data were adjusted for age, age², sex, percent GA and LA of European composition, body mass index, batch IDs, and the first five PCs of the reconstructed cell-specific profiles. A random effect for KC was included, and generalized linear mixed models with a Gaussian family were fitted using the *glmmTMB* R package v1.1.10^50^. For each gene, residuals from mixed model were extracted and standardized to unit variance prior to downstream differential expression analyses.

To identify DEGs across smoking groups, we used the *limma* R package v3.62.2^51^. A design matrix without an intercept was constructed to facilitate pairwise contrasts. A linear model was fitted to the scaled residuals using *lmFit*, followed by contrast specification for two comparisons: CS versus NS, and FS versus NS. The contrast matrix was applied using *contrasts*.*fit*, and empirical Bayes moderation was performed with *eBayes*, with trend moderation enabled. Multiple testing correction was performed using the Benjamini–Hochberg (BH) FDR. To minimize false positives, DEGs were filtered to retain genes with appreciable pseudobulk expression level >0.5 transcripts per million (TPM) in nucleated cell types and >0 TPM (gene enrichment) in anucleate cells (RBCs and platelets). Pseudobulk expression or enrichment data were generated by averaging gene expression or enrichment across similarly annotated cell types in the scRNA-seq reference.

To assess the stability of estimates deconvolved and reconstructed by the InstaPrism^46^, we implemented a bootstrap resampling procedure. For each sample, bulk RNA-seq counts were resampled independently 100 times using a multinomial resampling, preserving the total counts and relative gene expression proportions. For each gene-cell-sample combination, we calculated the coefficient of variation (CV) as the standard deviation divided by the mean of bootstrap estimates to measure relative variability, and the coefficient of determination (R²) from a linear model of expression values against bootstrap iteration index to detect systematic iteration-related trends. Genes with low variability (CV < 0.3) and low systematic bias (R² < 0.1) were retained. These confidence metrics were used to evaluate gene-level signals in downstream analysis at the inferred cell types.

The identified DEGs were classified into three tiers based on cross-cohort overlap and concordance in effect direction: Tier-1 (high confidence), genes overlapping across FHS, CARDIA, and WHI with concordant effects (FDR < 0.05); Tier-2 (moderate confidence), genes overlapping between two cohorts with concordant effects (FDR < 0.05, or FDR < 0.10 in FHS for CARDIA and WHI comparisons); and Tier-3 (plausible/exploratory), genes with discordant effect directions or without cross-cohort overlap.

### Co-expression network analyses

Weighted gene co-expression network analyses (WGCNA)^52^ were performed on DEGs classified as Tier-1 and Tier-2. Smoking-associated genes and modules (correlations P < 0.05) were retained. Driver (hub) genes were defined as those exhibiting the highest degree of connectivity within OmniPath-based gene-transcription factor regulatory networks (GRNs). GRNs and hub genes were identified in NetworkAnalyst v4.5.2^53^, with the total set of module-specific smoking-associated genes used as the background.

### Enrichment analyses

Gene ontology analyses were performed using PANTHER GO-Slim Biological Process v19.0^54^, with the total set of studied genes used as the background. Disease analyses were conducted using Enrichr^55^ on cell-specific smoking-associated genes, based on the Jensen DISEASES Experimental database^56^, with the total set of studied genes used as the background. Pathway enrichment analyses were performed using Reactome Pathways database, implemented in Enrichr^55^. To identify pathways enriched in WGCNA-derived smoking-associated modules, where module-specific genes were used as the input gene set, and the total set of differentially smoking-associated genes as the background.

### Mediation analyses

Mediation analyses were performed to evaluate whether or not the effects of smoking on clinical phenotypes were mediated through gene expression. Blood pressure was measured by the examining clinic physician, and the mean SBP and DBP values were used for analysis. Hypertension was defined as SBP ≥ 130 mm Hg, DBP ≥ 80 mm Hg, or self-reported use of antihypertensive medication. The eGFR, in mL/min/1.73 m², was calculated using the simplified Modification of Diet in Renal Disease Study equation^57, 58^. The CRP was measured using a high sensitivity Dade-Behring BN 100 nephelometer. FEV1 and FVC were measured using a Collins CPL dry rolling seal spirometer with Collins 2000 Plus/SQL software (Collins Medical, Inc., Braintree, MA). The highest acceptable value was used according to American Thoracic Society/European Respiratory Society guidelines^59^. For each gene associated with the clinical phenotypes of interest, mediation models were implemented using the *mediation* R package v4.5.1^60^, based on a counterfactual framework to estimate the average causal mediation effect (ACME), average direct effect (ADE), total effect, and proportion mediated. Cell- and gene-specific datasets were constructed from disease enrichment results (**Table S38**). Smoking status was treated as a categorical variable with NS as the reference group. For each gene, a linear mixed-effects model was fitted for the mediator and a corresponding mixed-effects model was fitted for the outcome, adjusting for same set of covariates as previously described. Mediation effects were estimated using a quasi-Bayesian approximation with 1,000 simulations. Multiple testing correction for ACME p-value was performed using the BH FDR method, and genes with FDR < 0.05 in ACME were considered to show significant mediation.

## Abbreviations

ACME: Average causal mediation effect ADE Average direct effect
CARDIA: Coronary Artery Risk Development in Young Adults study
CRP: C-reactive protein
CS: Current smokers
DBP: Diastolic blood pressure
DCs: Dendritic cells
DEGs: Differentially expressed genes
eGFR: Estimated glomerular filtration rate
FDR: False discovery rate
FEV1: Forced expiratory volume in 1 second
FHS: Framingham Heart Study
FS: Former smokers
FVC: Forced vital capacity
GA: Global ancestry
GRNs: Gene–transcription factor regulatory networks
KC: Kinship coefficient
LA: Local ancestry
MGI: Mouse Genome Informatics
NKs: Natural killer cells
NS: Never smokers
PBMCs: Peripheral blood mononuclear cells
PCs: Principal components
Prolif: A mixed population of proliferating immune cells
RBCs: Red blood cells (erythrocytes)
SBP: Systolic blood pressure
scRNA-seq: Single-cell RNA sequencing
TPM: Transcripts per million
WGCNA: Weighted gene co-expression network analysis
WHI: Women’s Health Initiative study

## Declarations

## Ethics approval and consent to participate

The Framingham Heart Study (FHS) was approved by the Institutional Review Board (IRB) of Boston University Medical Center. The Coronary Artery Risk Development in Young Adults Study (CARDIA) was approved by IRBs of all participating field centers and the coordinating center: The University of Alabama at Birmingham, Northwestern University, University of Minnesota, and Kaiser Foundation Research Institute. The Women’s Health Initiative (WHI) was approved by IRBs of all participating regional centers and the coordinating center: Fred Hutchinson Cancer Center, University at Buffalo, Brigham and Women’s Hospital, Wake Forest University, The Ohio State University, and Stanford University. All participants from relevant cohort studies have provided written informed consent prior to participation, including consent for the collection and use of biological samples and associated clinical data for research purposes. The present study analyzed previously collected, de-identified data in accordance with applicable ethical guidelines and regulations.

## Consent for publication

This study reports only cohort-level aggregated results and does not include any individually identifiable participant information.

## Availability of data and materials

Whole-genome sequencing (WGS), RNA sequencing (RNA-seq), and phenotypic data from the Framingham Heart Study (FHS), the Coronary Artery Risk Development in Young Adults Study (CARDIA), and the Women’s Health Initiative (WHI) used in this study are available through the National Heart, Lung, and Blood Institute’s (NHLBI) Trans-Omics for Precision Medicine (TOPMed) program (https://topmed.nhlbi.nih.gov/). These data are available under controlled access to protect participant confidentiality and privacy. Access may be obtained by submitting an ancillary study proposal through NHLBI TOPMed.

No custom software or algorithms were developed for this study. Analyses were performed using publicly available software and packages as described in the Methods. Analysis scripts used to implement the principal analyses are available at https://github.com/xzhang-research/smoking.git.

## Authors’ contributions

X.Z. and D.L. conceived the project. X.Z., M.H.C., F.T., and R.J. performed data preprocessing and quality control. X.Z. and M.H.C. performed statistical analyses. X.Z., T.H., M.H.C., M.L., J.H., D.C., J.L., L.H., C.K., and R.J. contributed to data acquisition. J.M.M., G.O., and D.L. provided funding for sample processing and sequencing in FHS; A.D.J. supported acquisition of the FHS platelet data; C.K. and A.P.R. supported acquisition of the WHI data; and J.L., L.H., and B.T. supported acquisition of the CARDIA data. X.Z. drafted the manuscript and prepared the figures and tables. All authors reviewed and edited the manuscript and provided critical intellectual feedback. D.L. supervised the project.

## Acknowledgements

This research was supported in part by the Intramural Research Program of the National Institutes of Health (NIH). The contributions of the NIH author(s) are considered Works of the United States Government.

The findings and conclusions presented in this paper are those of the author(s) and do not necessarily reflect the views of the NIH or the U.S. Department of Health and Human Services. This work utilized the computational resources of the NIH HPC Biowulf cluster (https://hpc.nih.gov).

Molecular data for the TOPMed program was supported by the NHLBI. Genome sequencing for “NHLBI TOPMed: Whole Genome Sequencing and Related Phenotypes in the Framingham Heart Study (FHS)” (phs000974) was performed at the Broad Institute Genomics Platform (3U54HG003067-12S2, HHSN268201600034I). RNASeq for “NHLBI TOPMed: Whole Genome Sequencing and Related Phenotypes in the FHS” (phs000974)” was performed at the Northwest Genomics Center (HHSN268201600032I). Genome sequencing for “NHLBI TOPMed: Whole Genome Sequencing and Related Phenotypes in the Coronary Artery Risk Development in Young Adults Study (CARDIA)” (phs001612) was performed at the Baylor College of Medicine Human Genome Sequencing Center (HHSN268201600033I). Genome sequencing for “NHLBI TOPMed: Whole Genome Sequencing and Related Phenotypes in the Women’s Health Initiative (WHI)” (phs001237) was performed at the Broad Institute Genomics Platform (HHSN268201500014C). RNASeq for “NHLBI TOPMed: Whole Genome Sequencing and Related Phenotypes in the WHI” (phs001237)” was performed at the Broad Institute Genomics Platform (HHSN268201600034I). Core support including centralized genomic read mapping and genotype calling, along with variant quality metrics and filtering were provided by the TOPMed Informatics Research Center (3R01HL-117626-02S1; contract HHSN268201800002I). Core support including phenotype harmonization, data management, sample-identity QC, and general program coordination were provided by the TOPMed Data Coordinating Center (R01HL-120393; U01HL-120393; contract HHSN268201800001I). We gratefully acknowledge the studies and participants who provided biological samples and data for TOPMed.

The FHS acknowledges the support of contracts NO1-HC-25195, HHSN268201500001I, 75N92019D00031 and 75N92025D00012 from the National Heart, Lung and Blood Institute, grant supplement R01 HL092577-06S1, and TOPMed X01 HL139389 for this research. We also acknowledge the dedication of the FHS study participants without whom this research would not be possible.

The CARDIA is conducted and supported by the National Heart, Lung, and Blood Institute (NHLBI) in collaboration with the University of Alabama at Birmingham (75N92023D00002 & 75N92023D00005), Northwestern University (75N92023D00004), University of Minnesota (75N92023D00006), and Kaiser Foundation Research Institute (75N92023D00003). This manuscript has been reviewed by CARDIA for scientific content. We also acknowledge the dedication of the CARDIA study participants without whom this research would not be possible.

The WHI program is funded by the National Heart, Lung, and Blood Institute, National Institutes of Health, U.S. Department of Health and Human Services through 75N92021D00001, 75N92021D00002, 75N92021D00003, 75N92021D00004, 75N92021D00005. This manuscript has been reviewed by WHI for scientific content. A list of WHI investigators please visit: https://s3-us-west-2.amazonaws.com/www-whi-org/wp-content/uploads/WHI-Investigator-Long-List.pdf. We also acknowledge the dedication of the WHI study participants without whom this research would not be possible.

## Disclaimer

The findings and conclusions presented in this paper are those of the author(s) and do not necessarily reflect the views of the NIH or the U.S. Department of Health and Human Services.

