## Supplemental Figures for "Population-Scale Single-Cell-Guided Reconstruction Reveals Cell-Specific Gene Expression Signatures of Cigarette Smoking"

**Corresponding author:** Daniel Levy (levyd@nhlbi.nih.gov)

**This document contains Supplementary Figures S1-S6 accompanying the manuscript. Figure legends are provided below each figure.**

**Contents**

**Figure S1.** Construction and annotation of the single-cell RNA-seq (scRNA-seq) reference for whole blood transcriptome deconvolution	2

**Figure S2.** Distribution of estimated cell fractions across study cohorts	3

**Figure S3.** Correlation between estimated and measured major blood cell fractions in the Framingham Heart Study (FHS)	4

**Figure S4.** Sensitivity analyses adjusting for alcohol consumption and physical activity	5

**Figure S5.** Cross-cohort replication of smoking-associated whole-blood differential gene expression	6

**Figure S6.** Expression of canonical cell-type marker genes in bulk and reconstructed T cells	7

**Figure S7.** Cross-cohort replication of positively and negatively associated monocyte and monocyte subtype differential gene expression	8

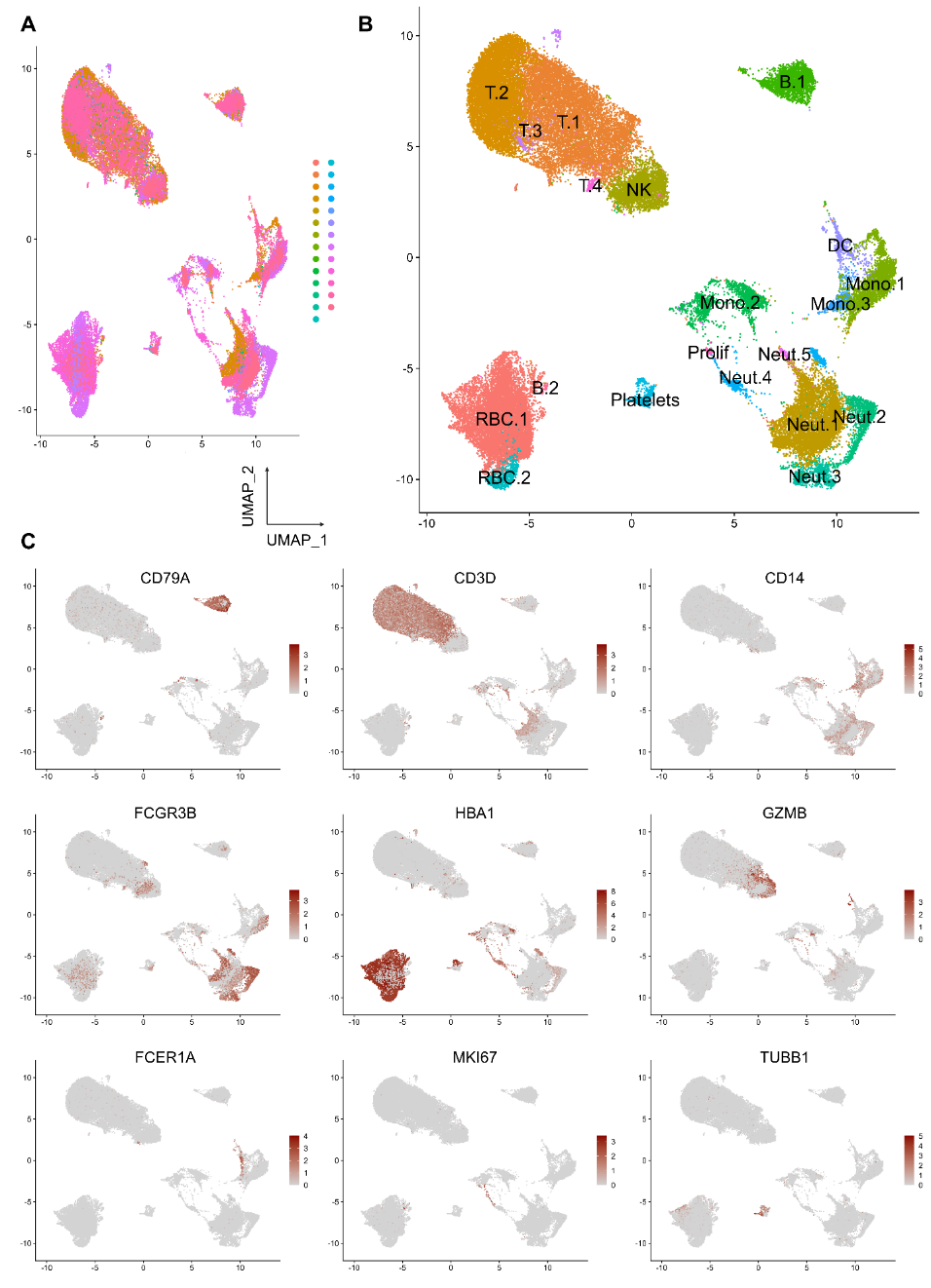

**Figure S1. Construction and annotation of the single-cell RNA-seq (scRNA-seq) reference for whole blood transcriptome deconvolution.** (A) Uniform Manifold Approximation and Projection (UMAP) visualization of the integrated scRNA-seq data comprising high-quality cells from 27 healthy donors after quality controls. Cells are colored by individual donor, demonstrating successful integration across datasets and minimal batch effects after Harmony correction (see Materials and Methods). (B) UMAP visualization of the integrated reference data colored by annotated cell type. (C) Expression of representative marker genes used to validate cell type annotations. Canonical markers include *CD79A* (B cells), *CD3D* (T cells), *CD14* (monocytes [Mono]), *FCGR3B* (neutrophils [Neut]), *HBA1* (red blood cells [RBC]), *GZMB* (natural killer cells [NK]), *FCER1A* (dendritic cells [DC]), *MKI67* (proliferating cells [Prolif]), and *TUBB1* (platelets). Color intensity indicates normalized gene expression, with darker colors representing higher expression.

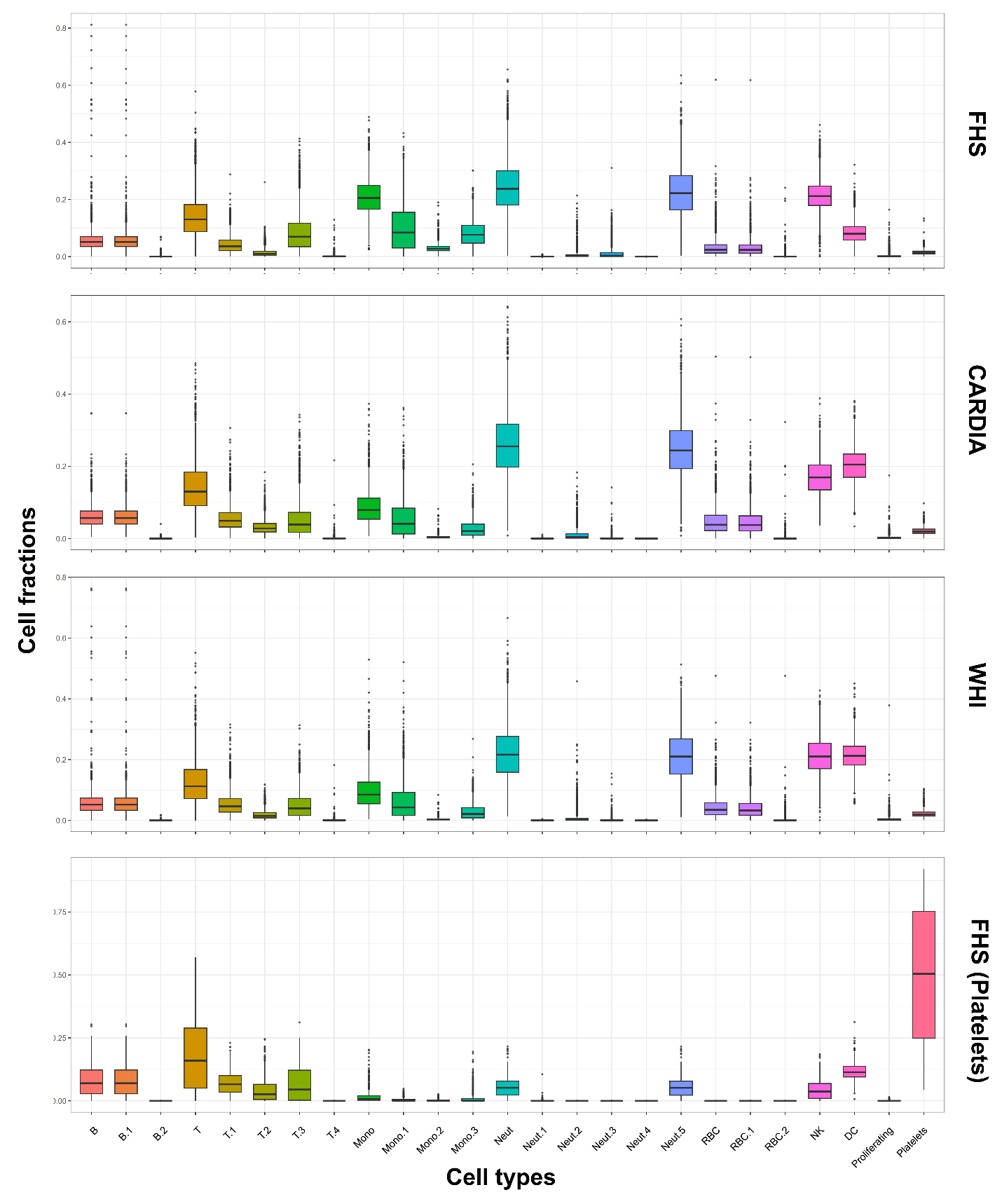

**Figure S2. Distribution of estimated cell fractions across study cohorts.** Estimated cell fractions reconstructed from bulk RNA-seq using the scRNA-seq reference data are shown for FHS, CARDIA, WHI, and FHS platelet-enriched RNA-seq samples. Boxplots summarize the distribution of estimated fractions for each of the 20 annotated cell populations. Cell fractions range from 0 to 1 and represent the estimated proportion of each cell population within each sample.

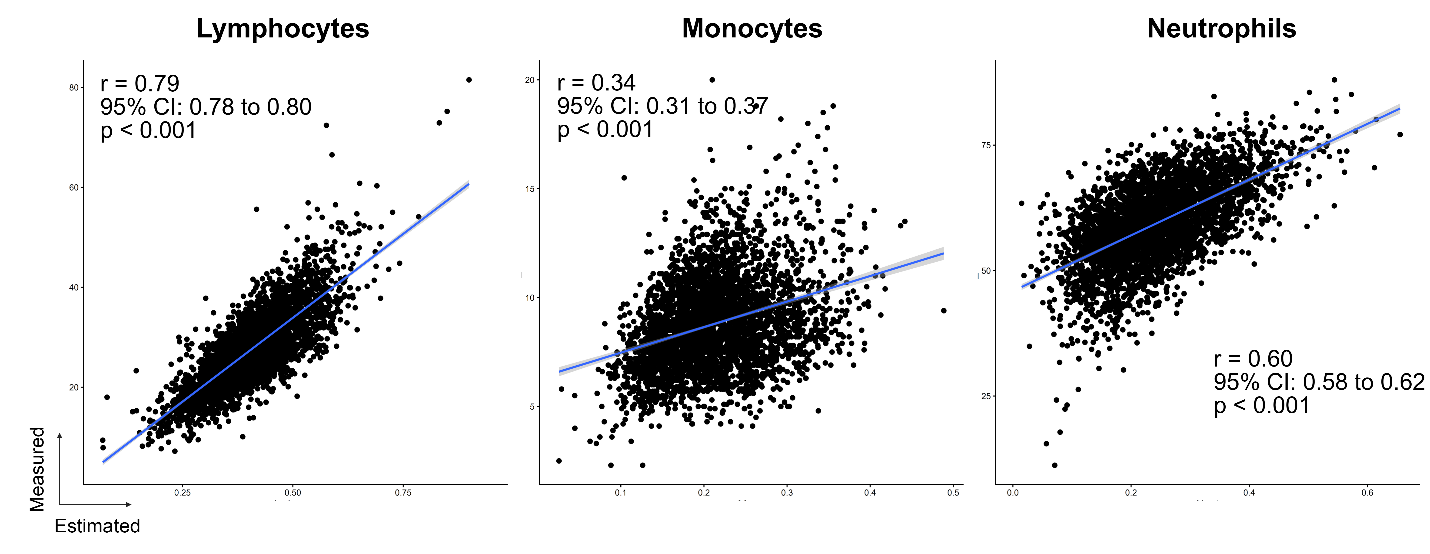

**Figure S3. Correlation between estimated and measured major blood cell fractions in the Framingham Heart Study (FHS).** Scatterplots compare estimated cell type fractions reconstructed from bulk whole blood RNA-seq with hematology analyzer measurements for lymphocytes, monocytes, and neutrophils. Each point represents one participant. Blue lines indicate linear regression fits with 95% confidence intervals (CI) (shaded). Pearson correlation coefficients (r), 95% CI, and P values are displayed in each panel.

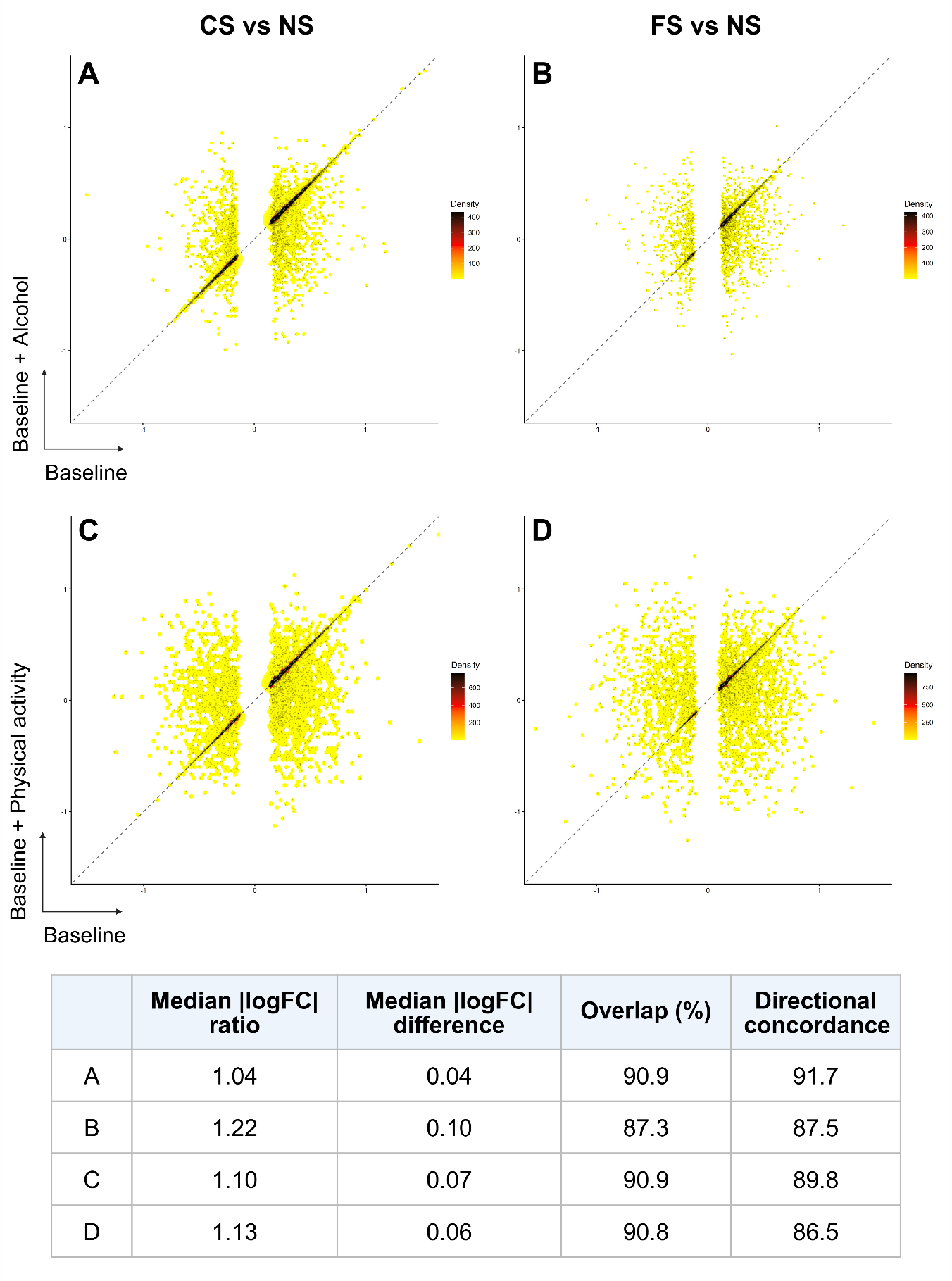

**Figure S4. Sensitivity analyses adjusting for alcohol consumption and physical activity.** Adjustment for alcohol consumption or physical activity had minimal impact on the bulk results, with 87%–91% DEG overlap, 87%–92% directional concordance, and median |logFC| difference values ranging from 0.04 to 0.10 compared with the baseline models.

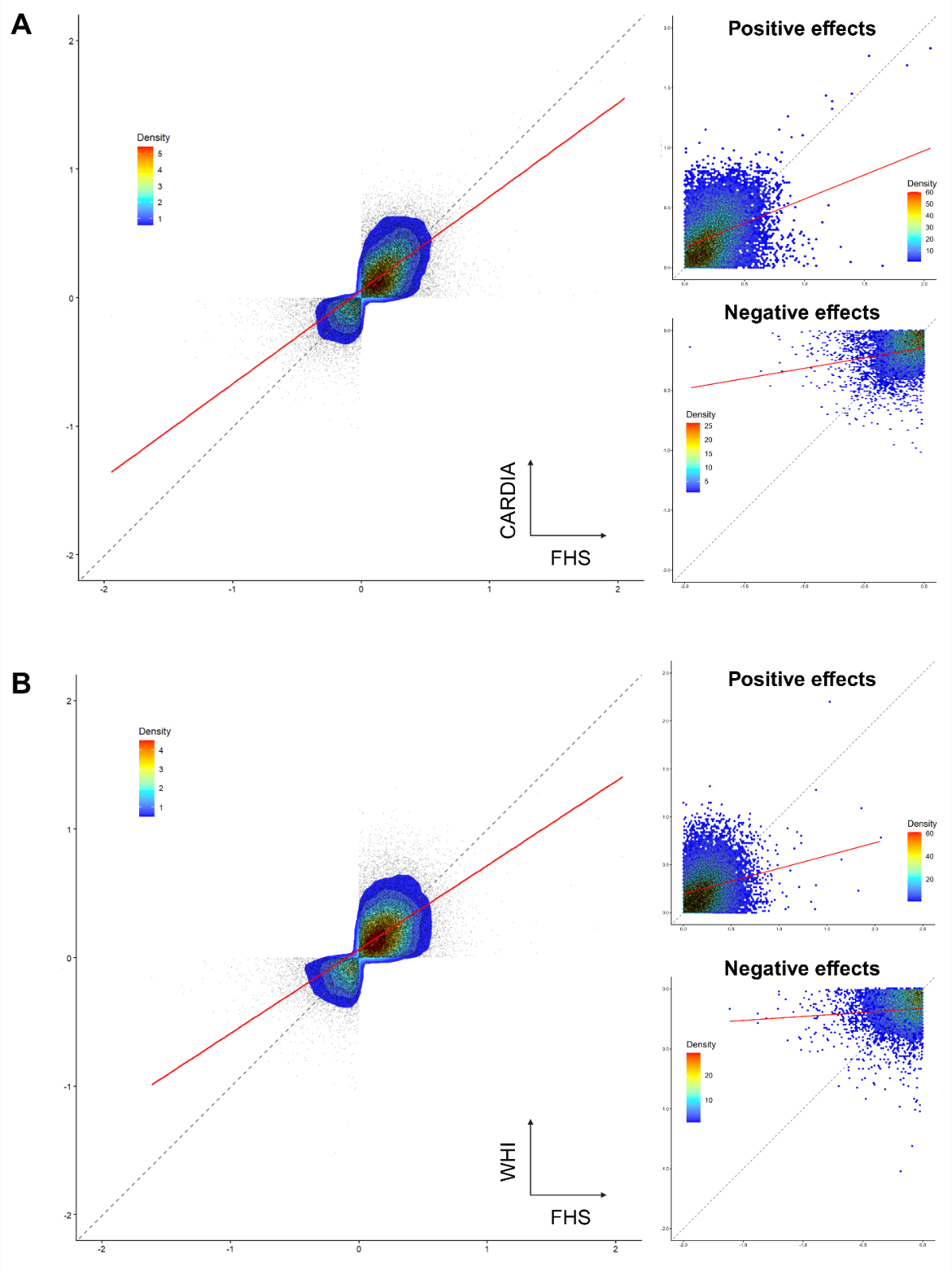

**Figure S5. Cross-cohort replication of smoking-associated whole-blood differential gene expression.** Effect sizes (log_2_ fold changes) for current versus never smoker DEGs identified in FHS were compared with corresponding effect sizes in the CARDIA and WHI cohorts. Overall concordance is shown in the main panels, with positive and negative effect genes displayed separately in the right panels. Pearson correlation coefficients (r), regression slopes, and intercepts are reported in Supplementary Table S7. The gray dashed line denotes the line of identity, the red line denotes the fitted regression line, and point colors represent local point density.

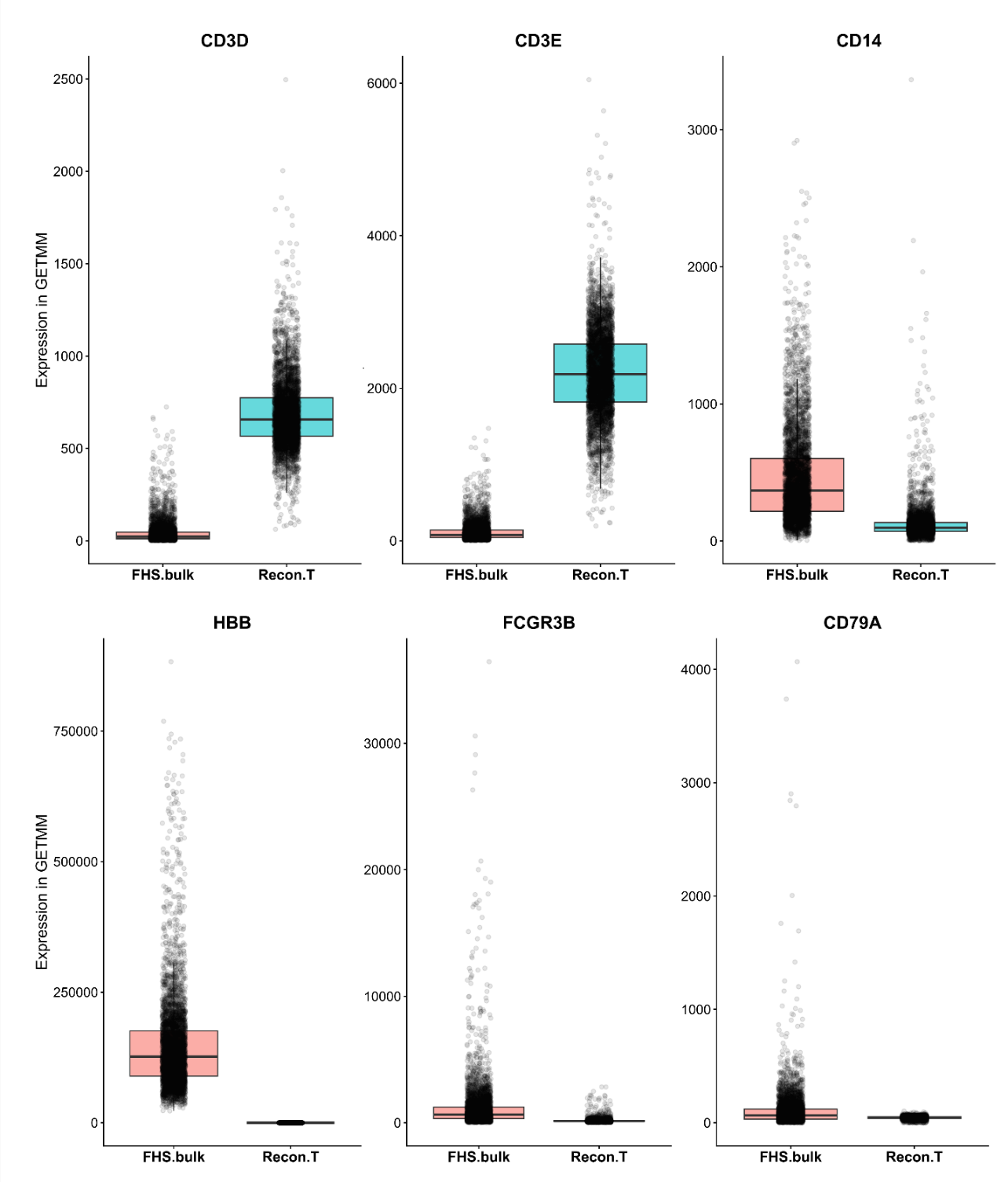

**Figure S6. Expression of canonical cell-type marker genes in bulk and reconstructed T cells.** Boxplots compare canonical marker gene expression between FHS whole-blood bulk RNA-seq (FHS.bulk) and reconstructed T-cell-specific expression profiles (Recon.T). Compared with FHS.bulk, Recon.T showed amplified T-cell marker signals (*CD3D* and *CD3E*) and attenuated non-T-cell marker signals, including *CD14* (monocytes), *HBB* (erythrocytes), *FCGR3B* (neutrophils), and *CD79A* (B cells).

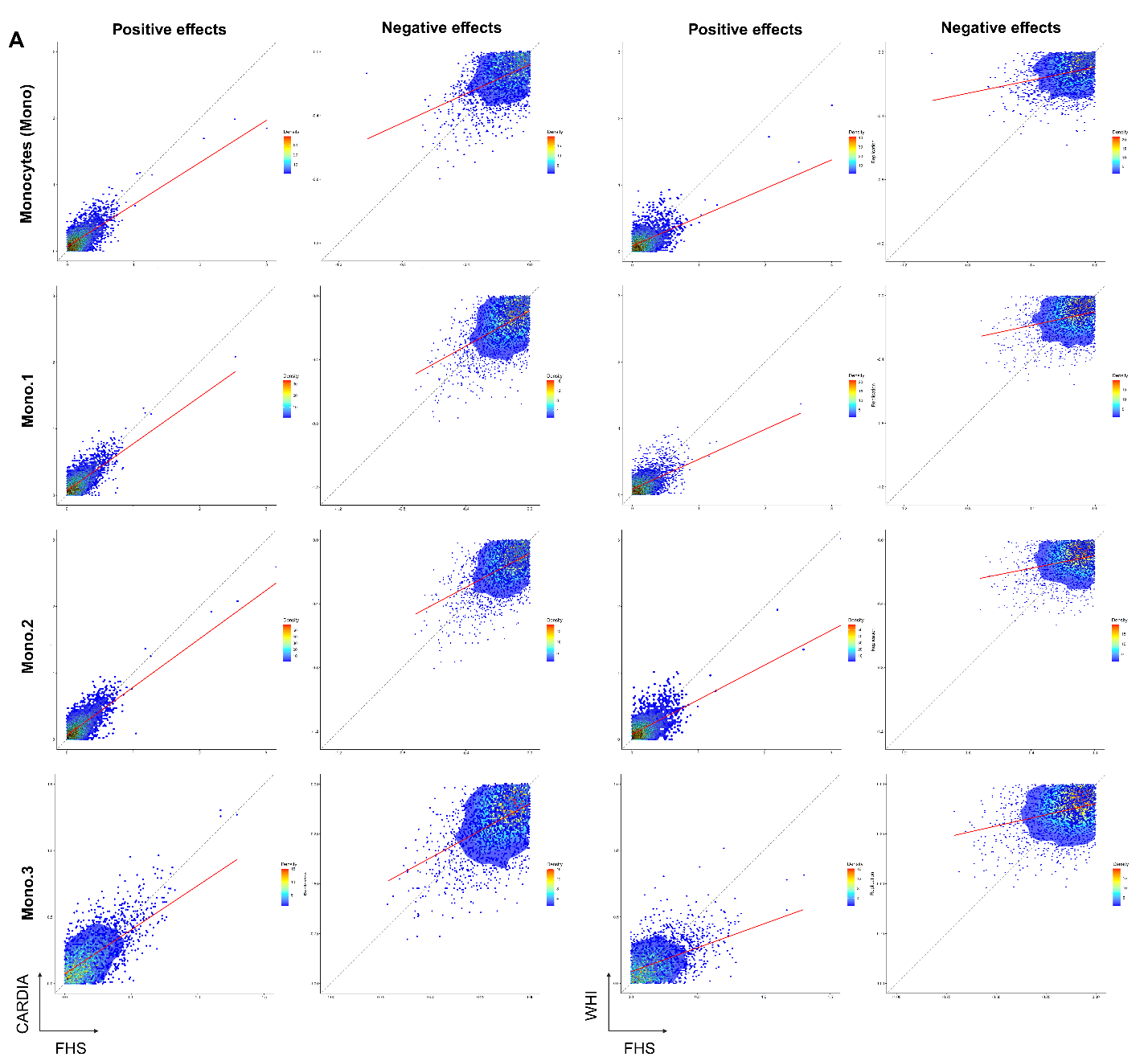

**Figure S7. Cross-cohort replication of positively and negatively associated monocyte and monocyte subtype differential gene expression.** Effect sizes (log_2_ fold changes) of positively and negatively associated DEGs identified in the FHS were compared with corresponding effect sizes in the CARDIA and WHI cohorts for monocytes and the three reconstructed monocyte subtypes (Mono.1–Mono.3). Pearson correlation coefficients (r), regression slopes, and intercepts are reported in Supplementary Table S7. The gray dashed line denotes the line of identity, the red line denotes the fitted linear regression, and point colors represent local point density.
